# Novel Tau Filament Fold in Diffuse 4R Tauopathy associated with Parkinsonism and Frontotemporal Dementia

**DOI:** 10.64898/2026.12.18.775148

**Authors:** Yang Shi, Chao Qi, Max H. Jacobsen, Jennifer Macdonald, Dongqi Zhang, Holly J. Garringer, Kelsey Cox, Bradley S. Glazier, Ruben Vidal, Kathy L. Newell, Alexey G. Murzin, Sjors H.W. Scheres, Michel Goedert, Bernardino Ghetti

## Abstract

We describe two cases with abundant 4R tau filamentous inclusions in nerve cells and glial cells, chiefly astrocytes. Severe neurodegeneration was observed in brainstem nuclei, subcortical cerebral and cerebellar nuclei, as well as in frontal and temporal cortices. In the most severely affected subcortical areas, astrocytic tau inclusions predominated, while in other areas neurons with inclusions were more numerous. In the cerebral cortex, there were more astrocytic than neuronal tau inclusions. Double-labelling immunofluorescence showed the presence of astrocytes that were either tau- or GFAP-positive. The latter were reactive and some astrocytes exhibited phagocytic characteristics. By electron cryo-microscopy (cryo-EM), the 4R tau filaments showed a novel two-layered tau filament fold that is unlike any of the previously described tau filament folds, indicating that this is a new neurodegenerative disease that we refer to as ‘Diffuse 4R Tauopathy (DiT) associated with parkinsonism and frontotemporal dementia.’ We name the new tau fold the ‘DiT fold.’ The same DiT fold was present in filaments extracted from the amygdala, the frontal cortex and the frontal white matter, indicating that the DiT fold is conserved between nerve cells and glia from different brain regions. In the amygdala, a minority variant of the DiT fold was also present.

## INTRODUCTION

Diseases with filamentous tau inclusions constitute a major group of neurodegenerative proteinopathies (36). Tauopathies are characterised by the accumulation of assembled tau made of either three repeats (3R), four repeats (4R) or 3R+4R. We and others are using electron cryo-microscopy (cryo-EM) to determine the atomic structures of the cores of tau filaments extracted from the brains of individuals with neurodegenerative diseases. Whereas tau filaments from individuals with a given disease share the same structures, specific tau folds characterise different diseases. Based on these findings, we have proposed a hierarchical classification of tauopathies, which complements the clinicopathological characterisation (40).

All tau folds comprise R3 and R4, as well as 10-13 amino acids of the sequence after R4. The folds of 3R+4R tauopathies, such as Alzheimer’s disease (AD) (8), primary age-related tauopathy (PART) (39), familial British and Danish dementias (40), Gerstmann-Sträussler-Scheinker (GSS) disease with *PRNP* mutation F198S (11), PrP cerebral amyloid angiopathy (PrP-CAA) with *PRNP* mutation Q160X (11), frontotemporal dementia and parkinsonism linked to chromosome 17 (FTDP-17T) caused by *MAPT* mutations V337M and R406W (29), chronic traumatic encephalopathy (CTE) (7), amyotrophic lateral sclerosis/parkinsonism-dementia complex (ALS-PDC) (26), subacute sclerosing panencephalitis (SSPE) (27) and vacuolar tauopathy (VT) (28) consist almost entirely of this sequence. The fold of 3R tauopathies, such as that of sporadic and inherited Pick’s disease, comprises most of R1 in addition to R3, R4 and 10-13 amino acids after R4 (6,30,41). The folds of sporadic 4R tauopathies, such as corticobasal degeneration (CBD), argyrophilic grain disease (AGD), progressive supranuclear palsy (PSP) and globular glial tauopathy (GGT) consist of the whole of R2, R3, R4 and 10-13 amino acids after R4 (40,47). At a second level of classification, for diseases with filaments made of 3R+4R tau isoforms, one can distinguish between Alzheimer and CTE folds, while for diseases with filaments made of 4R tau, one can differentiate between four-layered (CBD, AGD) and three-layered (PSP, GGT) tau folds. A third level of classification for 4R tauopathies is based on differences at the residue level between three- and four-layered folds.

Distinct conformers of filamentous tau define different tauopathies. When examining the tau folds from the brains of individuals with a clinicopathological diagnosis of PSP, we previously identified a case with a novel three-layered fold (40). Since this fold resembled the GGT and PSP folds, we named it the GGT-PSP-Tau, or GPT, fold. Following re-examination, this case was also histologically different from typical PSP, because of the severe involvement of the hippocampus. We named this condition LNT [Limbic-predominant Neuronal inclusion body 4-repeat (4R) Tauopathy], because of the presence of abundant spherical, 4R tau-immunoreactive, basophilic inclusions in the hippocampus and other brain regions.

Here we have used cryo-EM to determine the structures of tau filaments from two cases with abundant subcortical neuronal and astrocytic inclusions, as well as cortical astrocytic inclusions. We identified a novel two-layered 4R tau filament fold. We refer to this new condition as: ‘Diffuse 4R Tauopathy (DiT) associated with Parkinsonism and Frontotemporal Dementia.’

## MATERIALS AND METHODS

### Case history and clinical presentation

The clinical history of both male individuals with DiT was obtained from their medical records, which included clinical research information for Case 1. Neuroimaging data (one CT scan and one MRI scan) were available for Case 2. Case 1 died at age 76 years and Case 2 died at age 66 years.

### Molecular Genetics

Genomic DNA was extracted from frozen brain tissues. DNA samples were evaluated for their quantity and quality with the Qubit 4.0 fluorometer (Thermo Fisher). Whole genome sequencing (WGS) libraries were generated by using 200 ng DNA with the NEBNext Ultra II DNA PCR-free library prep kit for Illumina (New England Biolabs), following the manufacturer’s instructions. The sequencing libraries were multiplexed and clustered onto a flow-cell on the Illumina NovaSeq X instrument, following the manufacturer’s instructions. The samples were sequenced using a 2×150 bp paired end configuration. WGS was performed by GENEWIZ NGS Services (Azenta Life Sciences). Resulting variant call format files were analysed using the integrative genomics viewer (IGV) tool (33).

### Neuropathology

The postmortem delay was 6 h for the brain of Case 1 and 5 h for the brain and spinal cord of Case 2. The brains were hemisected along the mid-sagittal plane and the left hemibrains and segments of the spinal cord were fixed in 10% formalin. They were used for histology and immunohistochemistry. The right hemibrains and segments of the spinal cord were frozen and stored at -80° C. They were used for cryo-EM, biochemistry and molecular genetics. Tissue samples from the left hemibrains and spinal cord were dehydrated in graded alcohols, cleared in xylene, embedded in paraffin and sectioned at 8 μm thickness. Sections were then mounted onto glass slides, immersed in three xylene baths, run through a series of decreasing concentrations of alcohol, followed by rinsing in water.

#### Histology

Luxol Fast Blue-Haematoxylin&Eosin (LFB-H&E) staining, Perls’ Prussian blue for iron and Thioflavin S staining were carried out as described (9).

#### Manual immunohistochemistry

Slides with tissue sections were incubated at 60° C for 1-2 h, followed by three 5 min washes in xylene, three 3 min washes in 100% ethanol and incubation in 3% hydrogen peroxide for 15 min. The slides were then rinsed in distilled water and placed in 88% formic acid for 5 min. Heat-induced epitope retrieval (HIER) was used for antigen retrieval. Slides were placed in Diva Decloaker (Biocare) and pressure-cooked at 110° C for 10 min, followed by rising in tap water and blocking using 2.5% normal horse serum for 20 min. The primary antibodies were then added overnight at room temperature. The secondary antibodies were anti-mouse or anti-rabbit ImmPRESS HRP. 3,3’-diaminobenzidine (DAB) was used as the chromogen substrate. The slides were then counterstained with haematoxylin and cover-slipped.

#### Automated immunohistochemistry

For HIER, slides were placed in Diva Decloaker (Biocare) and put in a pressure cooker at specific temperatures (dependent on the antibody) for 30 min. Cooled slides were placed into an IntelliPATH FLX autostainer (Biocare) and the following protocol was used, with a wash step in-between each step. The slides were first treated with peroxidase for 5 min, followed by a background blocking agent for 10 min. Primary antibodies were added for 30 min at room temperature, followed by secondary antibodies for 10 min. Tertiary antibodies were added for 10 min (mouse) or 20 min (rabbit). Secondary and tertiary antibodies were part of one of two kits: Intellipath FLX universal detection kit (Biocare) for mouse primary antibodies and MACH3 rabbit HRP polymer kit (Biocare) for rabbit primary antibodies. Following antibody addition, DAB was added for 5 min. Tween-20 and haematoxylin were then applied for 10 min each, before the slides were counterstained with haematoxylin and cover-slipped.

#### Double-labelling immunofluorescence

Sections of frontal cortex, amygdala and hippocampus were deparaffinised and subjected to HIER. Cooled slides were rinsed in PBS and blocked using a premixed goat serum immunofluorescence blocking buffer (Cell Signalling). The primary antibodies (AT8 and anti-GFAP) were mixed and added to the slides at room temperature for 30 min. Following rinsing with PBS, the secondary antibodies [anti-mouse with Alexafluor 488 and anti-rabbit with Alexafluor 555 (both Thermo Fisher, 1:200) were added at room temperature for 30 min. Slides were then rinsed in PBS and DAPI (Thermo-Fisher, 5 mg/ml) was added at room temperature for 5 min, followed by cover-slipping with Prolong Gold Antifade Mountant (Invitrogen).

#### Digital pathology

Slides were digitised using the TissueScope LE120 (Huron Digital Pathology), with the resolution set at 0.3 μm/pixel. Raw image scans were compressed into whole slide images using JPEG. The final images were non-proprietary .tiff images and whole slide images were viewed using the HuronViewer1.31. Images were exported using the export tool in the HuronViewer1.31.

#### Primary antibodies

Formalin-fixed, paraffin-embedded tissue sections were stained with the following primary antibodies: AT8 (1:2,000, Thermo Fisher); RD3 (1:3,000, Thermo Fisher); RD4 (1:100, Millipore); Anti-4R tau (1:400, Cosmo Bio), NAB228 (1:200, Thermo Fisher); pS129 α-Synuclein (1:800, Abcam); pS409/pS410 TDP-43 (1:1,000, Thermo Fisher), IBA1 (1:200, Biocare), GFAP (1:1,000, Abcam).

### Immunoblotting

Immunoblotting was carried out as described (42). Samples were resolved on 4-20% Tris-Glycine gels and the primary antibodies [BR134, 1:4,000 (10); RD3, 1:1,000 (Millipore); RD4, 1:500 (Millipore) and anti-4R, 1:1,000 (Cell Signalling Technology)] were diluted in phosphate-buffered saline (PBS) plus 0.2% Tween-20 and 5% bovine serum albumin. The AD case used as a positive control has been described previously (15).

### Filament extraction

Sarkosyl-insoluble material was extracted from the amygdala of Case 1, the frontal cortex of Cases 1 and 2, as well as from the frontal white matter of Case 1, essentially as described (45). Briefly, tissues were homogenised with a Polytron in 40 volumes (w/v) of extraction buffer consisting of 10 mM Tris-HCl, pH 7.4, 0.8 M NaCl, 10% sucrose and 1 mM EGTA. Homogenates were brought to 2% sarkosyl and incubated for 30 min at 37° C. Following centrifugation at 7,000 g for 10 min, the supernatants were spun at 100,000 g for 60 min. Pellets were resuspended in extraction buffer (1 ml/g tissue) and diluted three-fold with a buffer containing 50 mM Tris-HCl, pH 7.5, 0.15 M NaCl and 0.2% sarkosyl, followed by ultracentrifugation at 100,000 g for 60 min. The resulting pellets were resuspended in a buffer containing 20 mM Tris-HCl, pH 7.4, 100 mM NaCl (100 μl/g tissue) and used for subsequent analysis.

### Cryo-EM sample preparation and data collection

Cryo-EM grids (Quantifoil 1.2/1.3, 300 mesh) were glow-discharged for 1 min using an Edwards (S150B) sputter coater. Three μl of the sarkosyl-insoluble fractions was applied to the glow-discharged grids, followed by blotting with filter paper and plunge freezing into liquid ethane using a Vitrobot Mark IV (Thermo Fisher) at 4° C and 100% humidity. Cryo-EM images were acquired on a Titan Krios microscope (Thermo Fisher) operated at 300 kV and equipped with either a Falcon-4i (Thermo Fisher) or a K3 (Gatan) electron detector. Images were recorded with a total dose of 40 electrons per Å^2^ and at pixel sizes of 0.824 Å (Falcon 4i), 0.930 Å (K3) or 0.826 Å (K3). See Table S1 for further details.

### Cryo-EM data processing

All data processing was performed using helical reconstruction in the RELION software package (12). The cryo-EM images were corrected with gain reference. Motion correction and dose weighting were performed using RELION’s own implementation programme (49). The contrast transfer function (CTF) was estimated using CTFFIND-4.1 (32). Filaments were manually picked and segments were extracted with a box size of 1,200 pixels and downscaled to 400 pixels. Reference-free 2D classification was performed to remove poor-quality particles. Selected class averages were re-extracted using a box size of 400 pixels. *Relion_helix_inimodel2d* was used to generate initial models *de novo* from 2D class averages based on filament crossover distances (35). Three-dimensional refinement was then performed in RELION, with further optimisation of the helical twist and rise using local searches. To further improve the resolution, Bayesian polishing and CTF refinement were performed (48–50). Final maps were sharpened using post-processing procedures in RELION, and resolution was determined based on gold-standard Fourier shell correlations (FSCs) between two independently refined half maps at the 0.143 criterion (Figure S1) (34).

### Model building and refinement

Atomic models were manually built *de novo* using Coot (5). Model refinements used PHENIX (1). Models were validated with MolProbity (3). Figures were prepared with ChimeraX (25) and PyMOL (38).

## RESULTS

### Clinical presentation

Case 1 presented at age 69 with symptoms of dementia and parkinsonism, including a shuffling gait in the absence of a resting tremor. He also experienced frequent falls. On the Blessed dementia scale, he was severely impaired and unable to perform all but the simplest tasks. He became progressively unable to recall recent events, talk, move or eat. PSP and multiple system atrophy were considered, but a definite clinical diagnosis was not made. The patient died aged 76. There was no family history of neurodegenerative disease.

Case 2 presented at age 63 with a 10-year history of sleep apnoea, a 4-year history of dysphagia and a 1-year history of parkinsonism with frequent falls. A dopamine transporter scan revealed reduced activity in the caudate nucleus and no activity in the globus pallidus. At age 64, cognitive decline and inappropriate behaviour were in evidence. At age 65, the patient experienced almost daily falls. An MRI scan revealed a severe atrophy of the frontal cortex and atrophy of the corpus callosum. At his final neurological assessment, the patient was diagnosed with parkinsonism consistent with PSP. He died at age 66, one month after a visit to the emergency room because of a fall resulting in a severe head trauma. A paternal uncle had been diagnosed with amyotrophic lateral sclerosis.

### Molecular Genetics

Next-generation sequencing showed that Cases 1 and 2 were homozygous for the *H1* haplotype of *MAPT*. The *APOE* genotypes were ε2/ε3 (Case 1) and ε3/ε3 (Case 2). Both cases were homozygous for *TMEM106B* variant NM018374.4:C.554g>c (rs3173615), which encodes S185. No known pathological variants were present in *ANXA11*, *APP*, *C9orf72*, *GRN*, *MAPT*, *PSEN1*, *PSEN2, SNCA* or *TARDBP*.

### Neuropathology

#### Case 1 of DiT

The brain weighed 1,381 g. The frontal and temporal lobes were mildly atrophic. Atheromatous changes affected the arteries of the circle of Willis, as well as at the level of the basilar artery, the posterior cerebral arteries and the left middle cerebral artery. Coronal sections showed a bulk reduction of the white matter of the centrum semiovale, a moderate atrophy of the corpus callosum, a mild atrophy of the caudate nucleus, a moderate atrophy of the thalamus, a severe atrophy of the subthalamic nucleus, a brownish discoloration of the globus pallidus and a severe discoloration of the anterior portion of the substantia nigra. The lateral and the third ventricles were moderately enlarged. A cavity resulting from an infarct was present in the corpus callosum near the cingulate gyrus. In the medulla, the substantia nigra and the locus coeruleus were moderately depigmented. The perivascular spaces were dilated throughout the grey and white matter.

#### Case 2 of DiT

The brain weighed 1,310 g. Arteries did not show any atheromatous changes. Perivascular spaces were dilated throughout the grey and white matter. The frontal lobes and the anterior parts of the temporal lobes were mildly atrophic. There was bruising of the left middle and inferior temporal gyri and subarachnoid diffusion of blood at the level of the left superior temporal gyrus. Evidence of haemorrhage was also present on the left side of the dura mater. In coronal sections, there was evidence of intraparenchymal haemorrhage in the left inferior temporal gyrus. Coronal sections also revealed a severe atrophy of the subthalamic nucleus and a mild atrophy of the head of the caudate nucleus, the thalamus and the corpus callosum, as well as a brownish discoloration of the globus pallidus. In the medulla, the substantia nigra and locus coeruleus were depigmented.

In both cases, staining with LFB-H&E showed a diffuse cerebral atrophy and a marked pallor of the myelin stain in the white matter of the frontal and temporal lobes, as well as of the internal capsule (Figure S2a). Neuronal loss affected most grey matter areas (Table 1). In the frontal and temporal cortices, neuronal loss was moderate and atrophic cells were frequently surrounded by multiple glial cells, indicative of neuronophagia. Nerve cell loss was most extensive in the cingulate gyrus, the amygdala, the hippocampus, the superior colliculus, the subthalamic nucleus and the substantia nigra. Perls’ Prussian blue staining revealed diffuse iron deposition in the putamen and the globus pallidus of Case 1 and milder iron deposition in the globus pallidus of Case 2. In the spinal cord of Case 2, there was mild neuronal loss in the anterior horn and pallor of the myelin stain, which was particularly severe at the level of the fasciculus gracilis (Figure S6a).

**Table 1.**

| **Anatomic Area** | **CASE 1** |  |  | **CASE 2** |  |  |
|  | **LFB-H&E** | **Tau** | **Tau** | **LFB-H&E** | **Tau** | **Tau** |
|  | **Neuronal Loss** | **Neuronal** | **Astrocytic** | **Neuronal Loss** | **Neuronal** | **Astrocytic** |
|---|---|---|---|---|---|---|
| Superior Frontal Cortex | ++ | + | +++++ | ++ | + | ++++ |
| Cingulate Gyrus | ++++ | + | +++++ | +++ | + | +++ |
| Middle Frontal Cortex | +++ | + | +++++ | + | + | ++++ |
| Inferior Frontal Cortex | + | + | + | ++ | + | ++++ |
| Superior Temporal Cortex | +++ | + | +++ | +++ | - | + |
| Middle Temporal Cortex | +++ | + | ++ | +++/++++ | + | ++ |
| Inferior Temporal Cortex | ++ | - | ++ | +++ | - | + |
| Precentral Gyrus | +/++ | ++ | +++++ | ++/+++ | + | + |
| Postcentral Gyrus | + | - | + | ++ | + | + |
| Calcarine Cortex | +++ | - | - | ++ | - | - |
| Caudate Nucleus | +++ | + | ++ | + | + | ++ |
| Putamen | + | + | ++ | ++ | + | + |
| Nucleus Accumbens | ++/+++ | + | + | + | + | + |
| Globus Pallidus | ++++ | + | + | +++ | + | + |
| Substantia Innominata | + | + | + | ++/+++ | + | + |
| Claustrum | + | + | + | + | + | + |
| Insular Cortex | +++ | + | +++++ | ++/+++ | + | +++ |
| Amygdala | +++/++++ | ++ | +++++ | +++ | ++ | + |
| Thalamus | ++ | + | ++ | ++ | + | + |
| Subthalamic Nucleus | +++ | ++ | +++ | +++ | ++ | +++++ |
| Hippocampus, anteriorly | +++/++++ | ++++ | +++++ | ++/+++ | ++ | + |
| Hippocampus | ++++ | + | +++ | ++ | + | + |
| Fascia Dentata | +++ | +++++ | + | ++ | ++ | + |
| Entorhinal Cortex | +++ | ++ | +++++ | +++ | + | +++ |
| Cerebellar Cortex | ++/+++ | - | + | ++/+++ | - | - |
| Dentate Nucleus | +++ | + | + | ++ | ++ | + |
| Periaqueductal Grey | +++ | + | +++++ | ++ | + | ++++ |
| Superior Colliculus | ++++ | ++ | ++ | +++ | + | + |
| Substantia Nigra | ++++ | + | + | ++++ | + | + |
| Red Nucleus | +++ | ++ | + | +++ | + | + |
| Locus Coeruleus | ++ | ++ | + | ++ | + | + |
| Raphe Nuclei | + | + | + | + | ++ | + |
| Pontine Nuclei | ++ | + | - | +/++ | + | + |
| Inferior Olivary Nucleus | +++ | + | + | ++ | + | + |
| Arcuate Nucleus | + | + | + | + | + | + |
| Spinal Cord, Cervical, Thoracic, Lumbar-Sacral | N/A | N/A | N/A | + | + | + |

### Immunohistochemistry

Both cases exhibited widespread and diffuse 4R tau inclusions in nerve cells and glial cells, chiefly astrocytes (Tables 1, S2; Figures 1-4, S2-S6, S9, S10). Moreover, there was a severe inflammatory response characterised by reactive GFAP-positive astrocytes and IBA1-positive microglia (Tables 1, S2; Figures S7, S8, S10).

**Figure 1.**
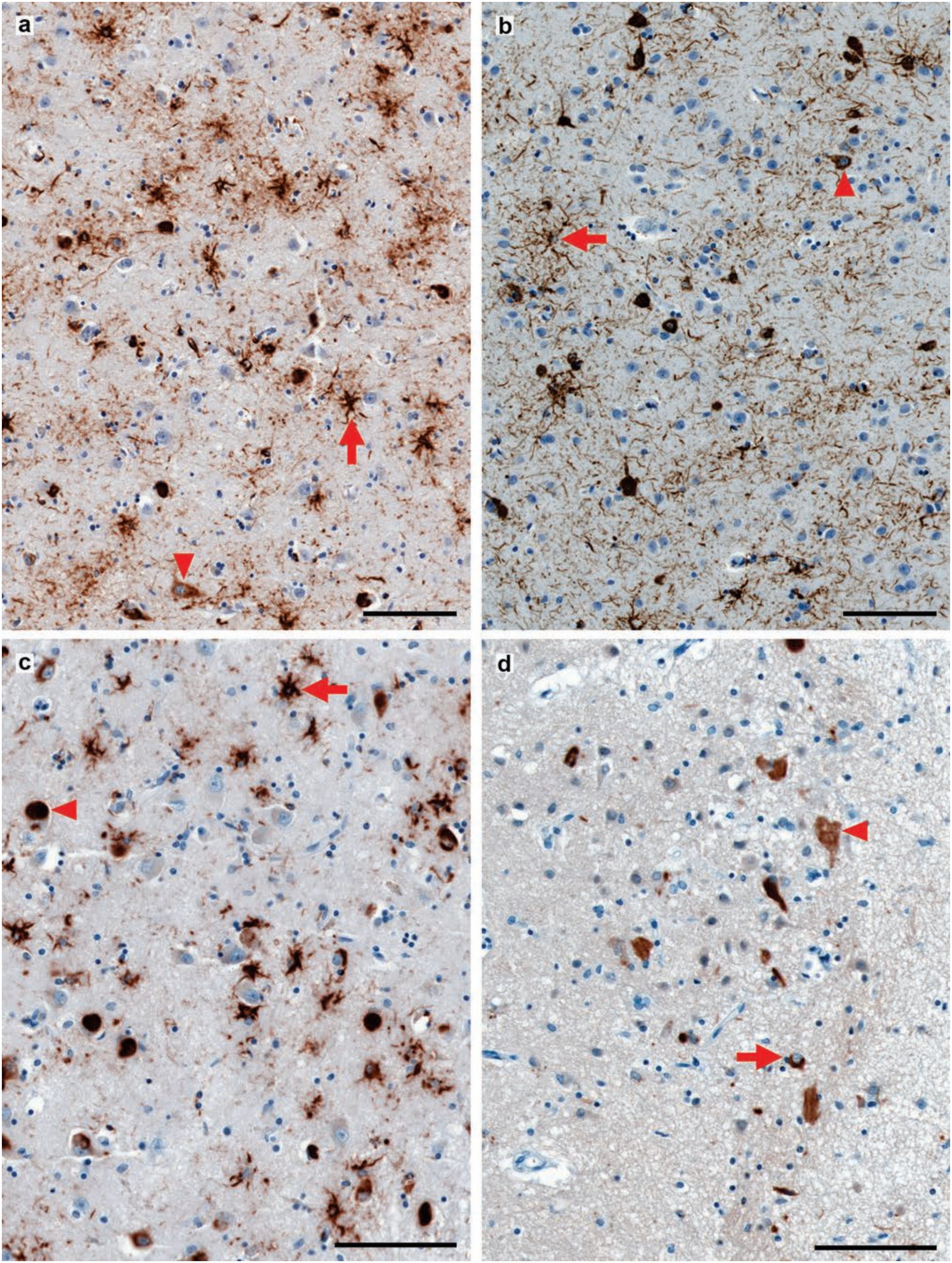
Tau pathology in the amygdala. Sections of the amygdala from Case 1 (a) and Case 2 (b) were labelled by anti-tau antibody AT8 and counterstained with haematoxylin. Sections from Case 1 were also labelled with anti-tau antibodies RD4 (c) and RD3 (d). AT8 and RD4 labelled cytoplasmic inclusions in neurons (arrowhead) and astrocytes (arrow). In Case 1, tau-positive astrocytes were more numerous than tau-positive nerve cells. RD3 labelled a small number of nerve cells (arrowhead) and glial cells (arrow). Scale bars, 100 μm (a-d).

**Figure 2.**
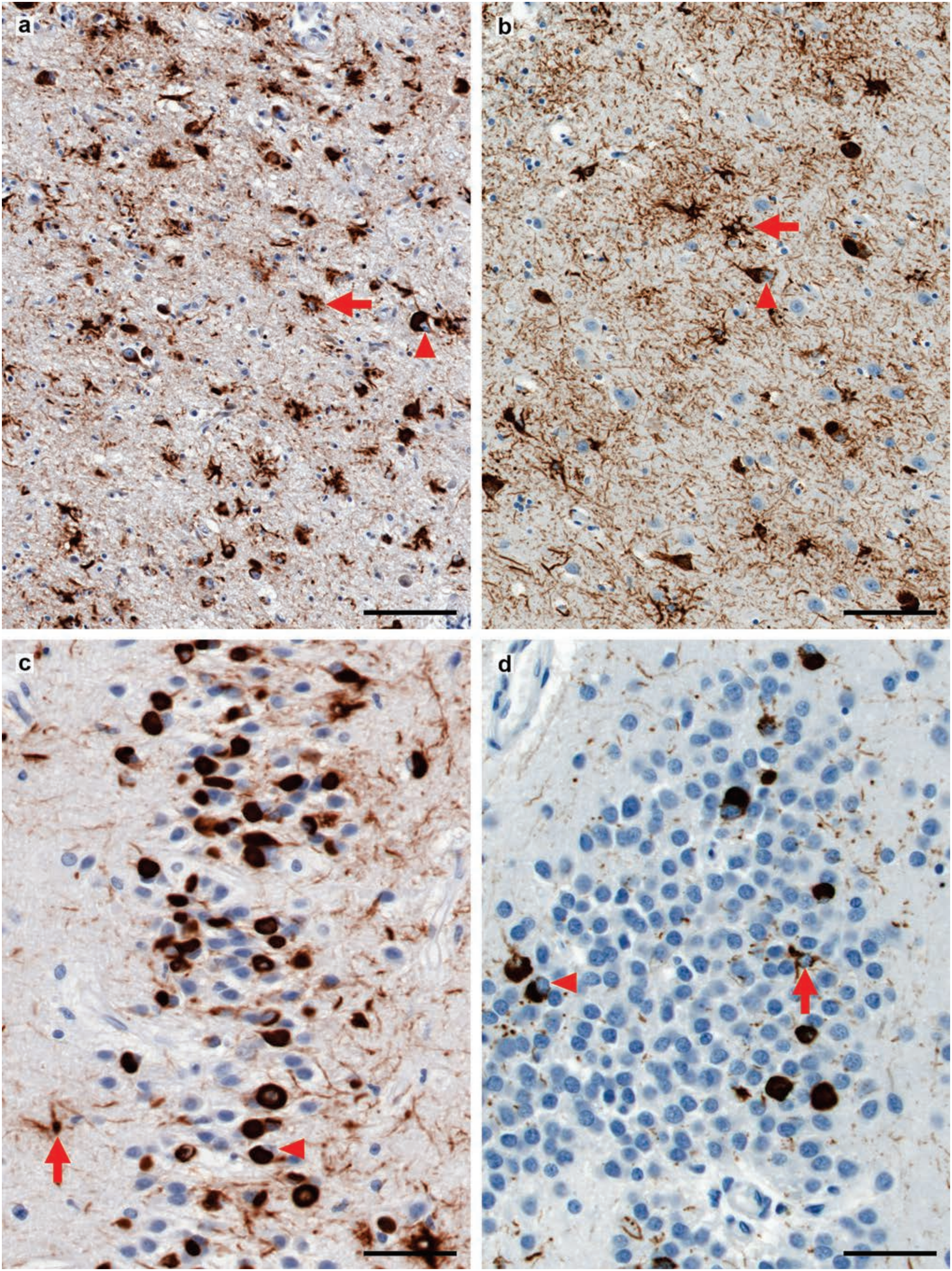
Tau pathology in the hippocampus. Sections from the CA1 region of the hippocampus from Case 1 (a) and Case 2 (b), as well as from the dentate gyrus of the hippocampus from Case 1 (c) and Case 2 (d) were labelled by anti-tau antibody AT8 and counterstained with haematoxylin. AT8 labelled cytoplasmic inclusions in nerve cells (arrowhead) and astrocytes (arrow). In the CA1 region from Case 1, tau-positive astrocytes were thorn-shaped, whereas they were ramified in the CA1 region from Case 2. In the dentate gyrus, tau-positive nerve cells were more numerous than tau-positive astrocytes. Scale bars, 100 μm (a,b); 50 μm (c,d).

**Figure 3.**
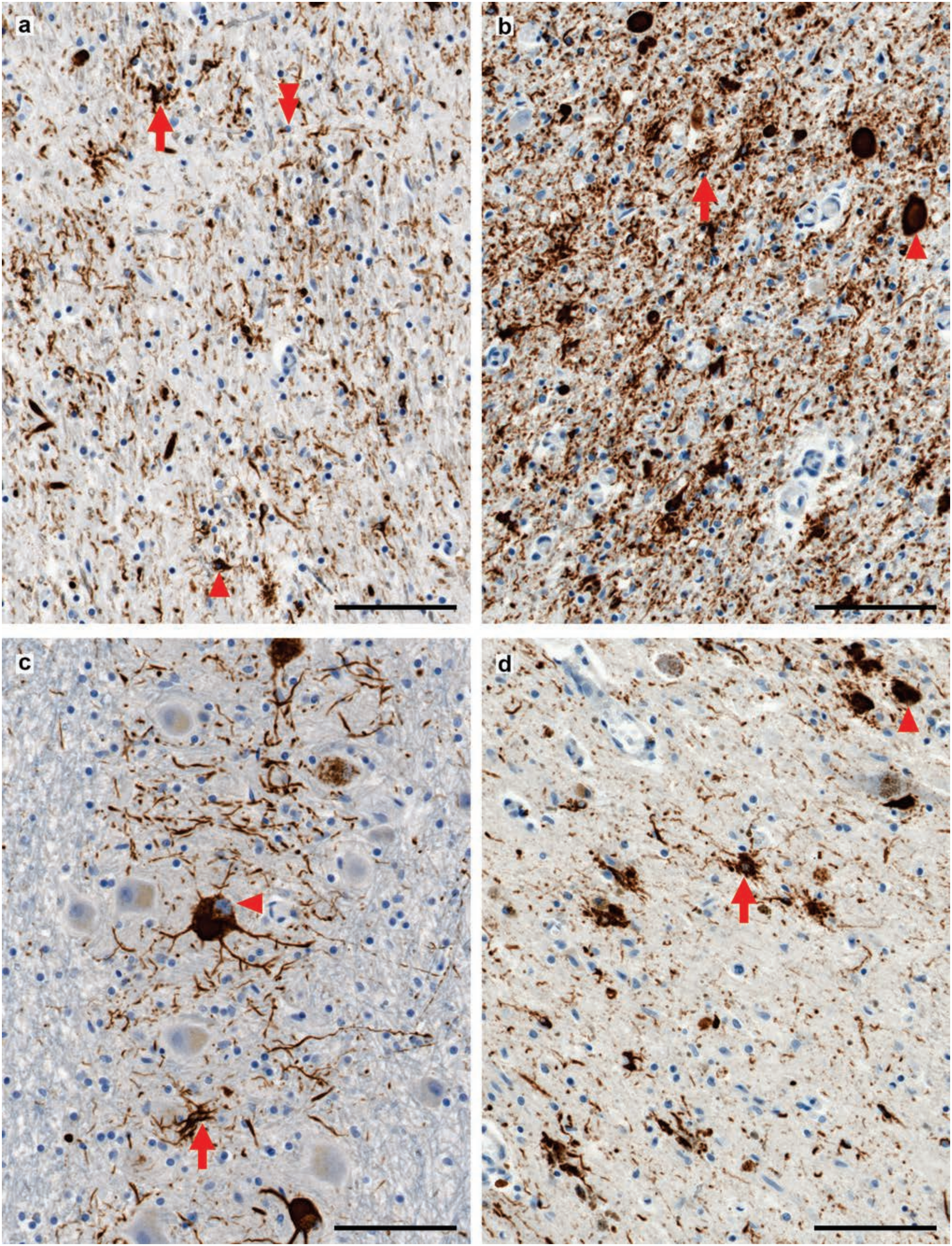
Tau pathology in subcortical, cerebellar and brain stem nuclei. Sections from globus pallidus (a), subthalamic nucleus (b), dentate nucleus (c) and substantia nigra (d) from Case 2 were labelled by anti-tau antibody AT8 and counterstained with haematoxylin. In the globus pallidus, AT8 labelled cytoplasmic inclusions in astrocytes (arrow), oligodendrocytes (double arrowhead) and a few small neurons (arrowhead). In the subthalamic nucleus, tau-positive inclusions were present in nerve cells (arrowhead), as well as in astrocytes (arrow). In the dentate nucleus, tau-positive inclusions in nerve cells (arrowhead) and astrocytes (arrow) were seen. In the substantia nigra, scattered nerve cells (arrowhead) and glia (arrow) were tau-immunoreactive. Scale bars, 100 μm (a-d).

**Figure 4.**
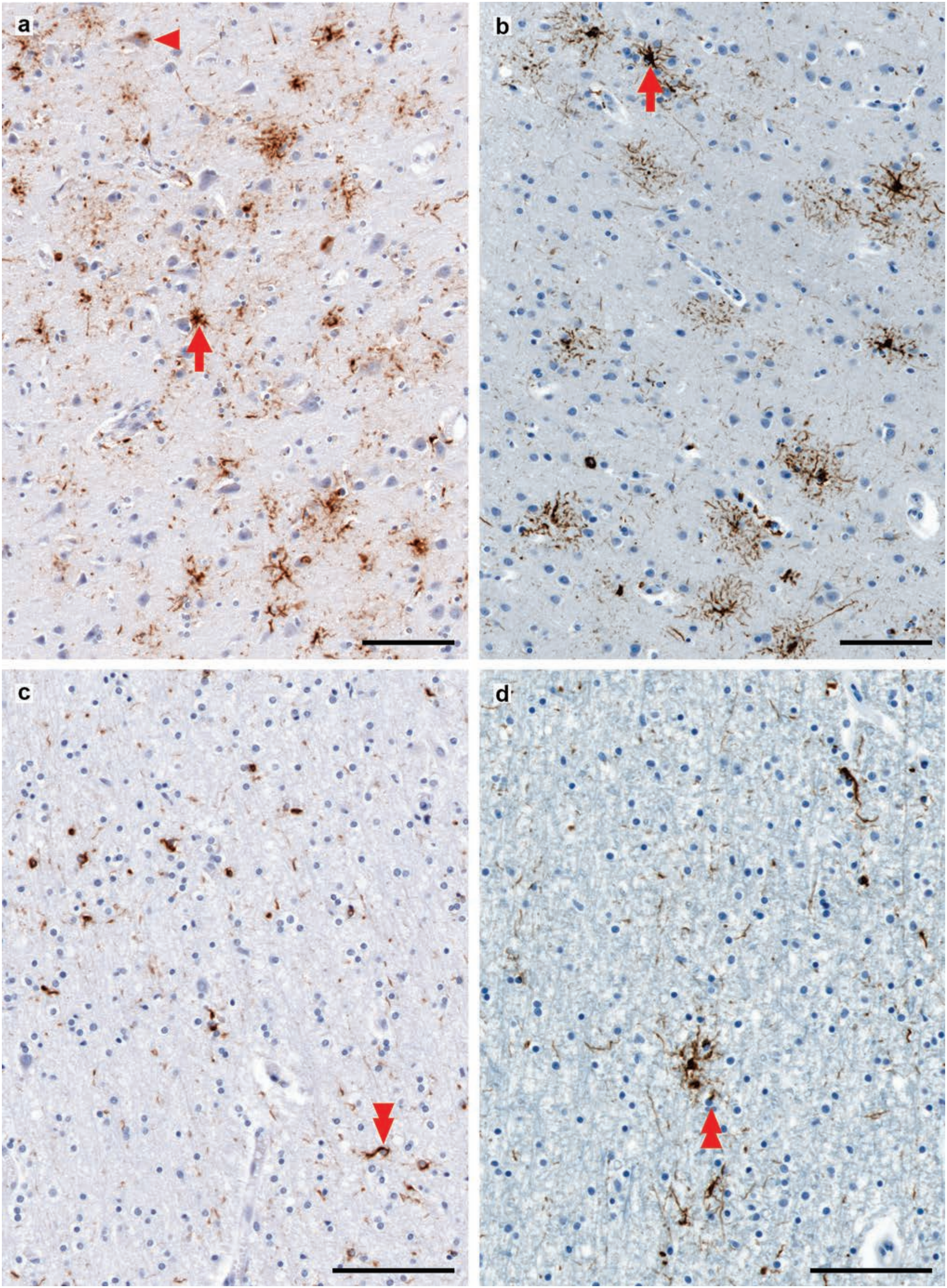
Tau pathology in the frontal cortex. Sections from the frontal cortex and the frontal white matter of Case 1 (a, c) and Case 2 (b, d) were labelled by anti-tau antibody AT8 and counterstained with haematoxylin. In the frontal cortex, AT8 labelled numerous astrocytes (arrow), but only a few nerve cells (arrowhead). In the frontal white matter, mostly oligodendroglial inclusions (double arrowhead) were labelled. Scale bars, 100 μm (a-d).

4R Tau pathology affected nerve cells, astrocytes and oligodendrocytes of most grey and white matter regions. Tau inclusions were present on a background of nerve cell loss and were more frequent in Case 1 than in Case 2. Intracytoplasmic inclusions occupied large portions of nerve cell bodies and nerve cell processes were similarly positive for tau. Most astrocytes with tau inclusions had a tufted appearance, but others were thorn-shaped or ramified. Globular glial tau inclusions were only rarely observed.

The subcortical grey matter was more severely affected by tau pathology than cortical regions, with higher ratios of neuronal to glial tau inclusions; however, in some regions, such as the subthalamic nucleus and the substantia nigra, where severe nerve cell loss had occurred, the ratio of glial cells with tau inclusions was higher (Figures 1-4). In the frontal and temporal cortices, astrocytic tau inclusions predominated (Figures 4, S10). Table 1 illustrates how each brain region differed within and between cases. In Case 1, the hippocampus had the largest number of neuronal tau inclusions, followed by the amygdala, the red nucleus and several brainstem nuclei (Figures 1a,c, 2a,c, S2). In Case 2, the hippocampus, the amygdala, the red nucleus, the dentate nucleus of the cerebellum and several brainstem nuclei had large numbers of neuronal tau inclusions (Figures 1b, 2b,d, 3c, S4b, S5). In both cases, the amygdala, the hippocampus, the globus pallidus, the subthalamic nucleus, the superior colliculus and the substantia nigra stood out because of the severity of nerve cell loss (Table 1; Figure 3b,d). Pathology was also severe in these areas, because of tau inclusions in glia (astrocytes and oligodendrocytes) and the remaining nerve cells. In the spinal cord of Case 2, tau-positive nerve cells and glia were present in the posterior grey, the intermediate zone and the anterior grey matter (Figure S6 b,c).

In Cases 1 and 2, GFAP and IBA1 preparations revealed a severe gliosis of the frontal and temporal cortex, the hippocampus and most subcortical and brainstem grey matter nuclei. Moderate astrocytic and microglial reactions were seen in subcortical white matter. In areas affected by gliosis, reactive astrocytes and reactive microglia were present. In the cerebral cortex, reactive gliosis was particularly severe in layers I, II, V and VI. Scattered GFAP-positive astrocytes were also seen in layers III and IV (Figures S8, S9a,b, S10). Double-labelling immunofluorescence showed populations of astrocytes that were tau- or GFAP-positive (Figure S8a-c). In Case 1, some GFAP-positive astrocytes contained tau-positive debris (Figure S8d-f). This was interpreted as the phagocytosis of dead neurons by astrocytes.

Co-pathologies of tau inclusions of the Alzheimer and CTE types were also observed (Figure 1d). In Case 1, sections of the entorhinal cortex, the hippocampus and the amygdala showed small clusters of RD3- and thioflavin S-positive neurons, consistent with Alzheimer-type tau pathology. AT8-stained sections showed small foci of tau-positive neurons and astrocytes in multiple brain areas, including the frontal cortex, the amygdala, and subependymal tissues near the fourth ventricle. In the latter, tau-positive glial processes surrounded multiple blood vessels, consistent with the pathology of CTE. Numerous Biondi bodies were present in ependymal cells. In Case 2, sections of the entorhinal cortex showed a few RD3- and thioflavin S-positive neurons, indicative of Alzheimer-type changes. In the frontal cortex, a small cluster of tau-positive neurons and astrocytes was observed near the bottom of a sulcus, consistent with the pathology of CTE. There was no evidence for α-synuclein or TDP-43 co-pathologies.

### Immunoblotting

Sarkosyl-insoluble fractions from the amygdala, the frontal cortex and the frontal white matter of Case 1, as well as from the frontal cortex of Case 2 were examined with anti-tau antibody BR134 (Figure 5a). All four samples showed two strong bands of 64 and 68 kDa, indicating the presence of full-length 4R tau. Bands of approximately 37 kDa were also observed, reminiscent of what has been described for CBD-tau (47). Similar findings were obtained with BR134 and 4R tau-specific antibodies RD4 and anti-4R tau (Figure 5b). Only weak staining was obtained with 3R tau-specific antibody RD3. A case of AD served as a positive control.

**Figure 5.**
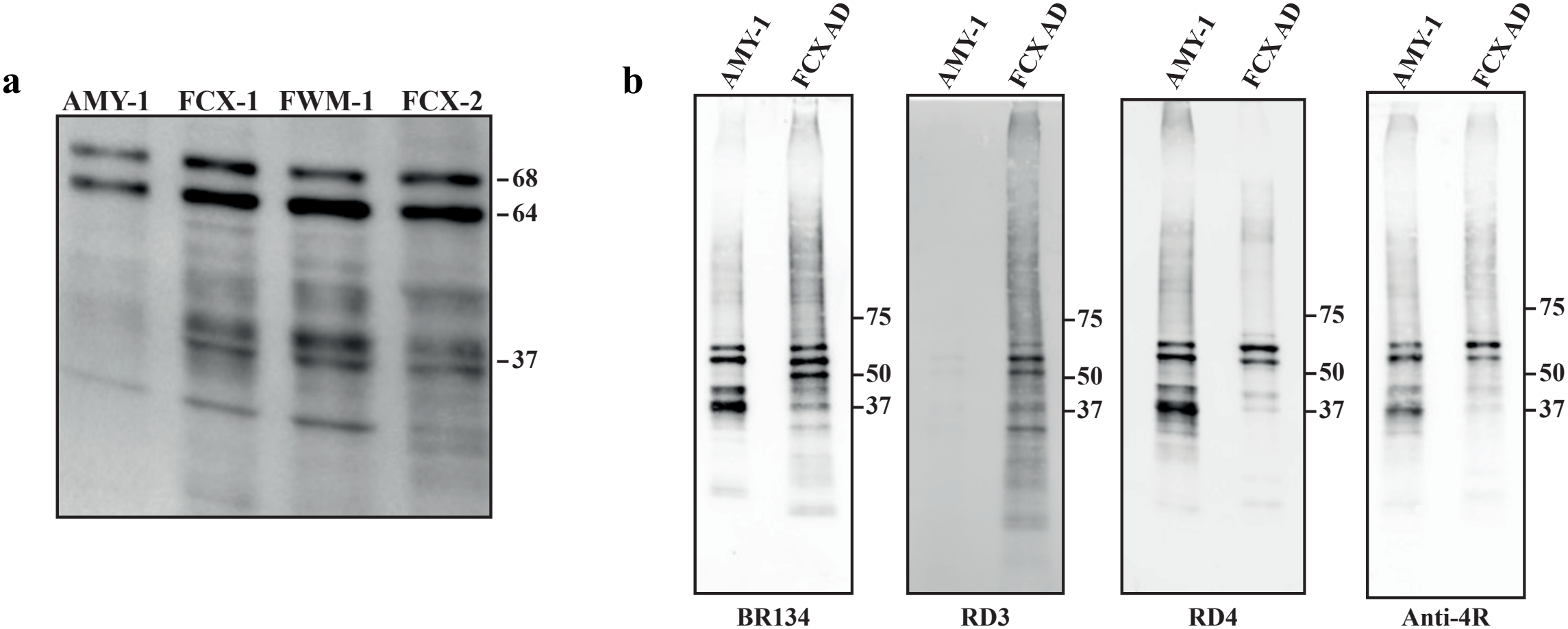
Immunoblot analysis. (a), Immunoblotting with anti-tau antibody BR134 of sarkosyl-insoluble fractions from the amygdala (AMY-1), the frontal cortex (FCX-1) and the frontal white matter (FWM-1) of Case 1, and from the frontal cortex (FCX-2) of Case 2. (b), Immunoblotting with anti-tau antibodies BR134, RD3, RD4 and anti-4R of sarkosyl-insoluble fractions from the amygdala of Case 1 (AMY-1) and the frontal cortex of a case of AD (FCX AD).

### Cryo-EM structures of tau filaments

In the amygdala from Case 1, we identified two types of tau filaments, which we refer to as Type I and Type II (Figure 6). Type I filaments consist of a single protofilament with a novel fold (the DiT fold); further 3D classification revealed two structural variants that we refer to as variants (a) and (b) of the DiT fold. Type II filaments are wider and consist of two Type I protofilaments with variant (a) of the DiT fold. The structures of Type I and Type II filaments were determined at resolutions of 2.5 Å [Type I variant (a)], 2.7 Å [Type I variant (b)] and 2.3 Å (Type II), respectively, allowing unambiguous model building into the cryo-EM maps. They accounted for 74% of tau filaments in the amygdala. In addition, paired helical (19%) and CTE Type I (7%) tau filaments were present (Figure 5). In the frontal cortex of Case 1, Type Ia (47%) and Type II (53%) DiT tau filaments were seen. The same filament types were also observed in frontal white matter of Case 1, but in different proportions (97% Type Ia, 3% Type II) (Figure 6). For DiT Case 2, we only determined the cryo-EM structures of Tau filaments from the frontal cortex. Type Ia (57%) and Type II (43%) filaments with the DiT tau fold were observed (Figure 6).

**Figure 6.**
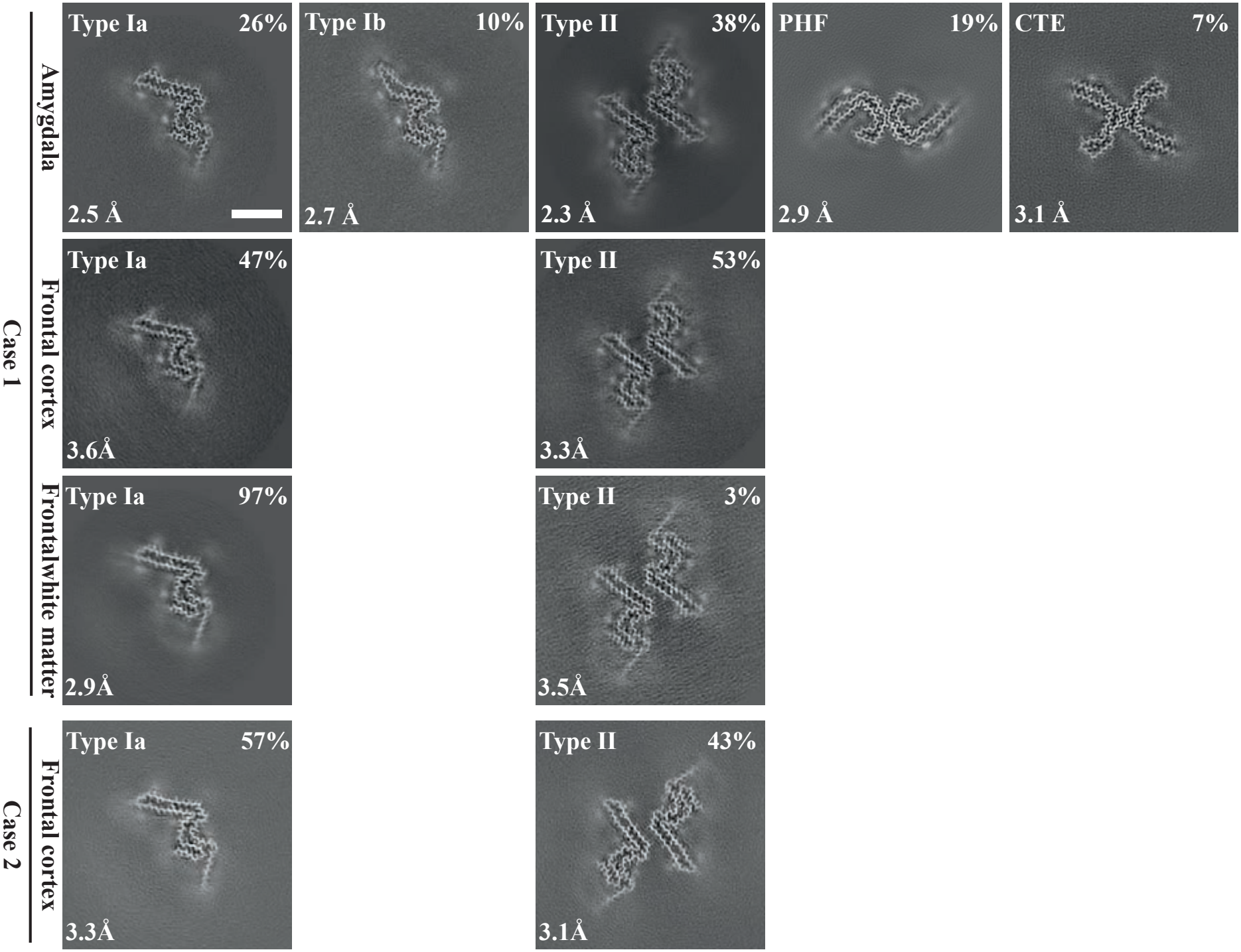
Cryo-EM cross-sections and immunoblot analysis of DiT tau filaments. Cross-sections through the cryo-EM reconstructions, perpendicular to the helical axis and with a projected thickness of approximately one rung, are shown for tau filaments extracted from the amygdala, the frontal cortex and the frontal white matter of Case 1, as well as from the frontal cortex of Case 2. The resolution of the reconstructions and the percentage of each filament type are indicated. Scale bar, 5 nm.

The DiT fold extends from residues G273-T377 of tau (Figure 7); it comprises the whole of R2, R3 and R4, as well as the penultimate two residues of R1 and nine residues after R4. Variant (a) of the DiT fold contains 11 and variant (b) contains 12 β-strands. Except for the first and the last β-strands, the DiT fold forms two antiparallel layers that are pleated in two places. The N-terminal strand folds back on the middle segment of R2, forming a short third layer, whereas the C-terminal strand sticks out, held in place by a salt bridge between residues D283 and K370. Protruding on the opposite side of the DiT fold, there is a long hairpin-like arm made of R3 and residues 337-341 from R4.

**Figure 7.**
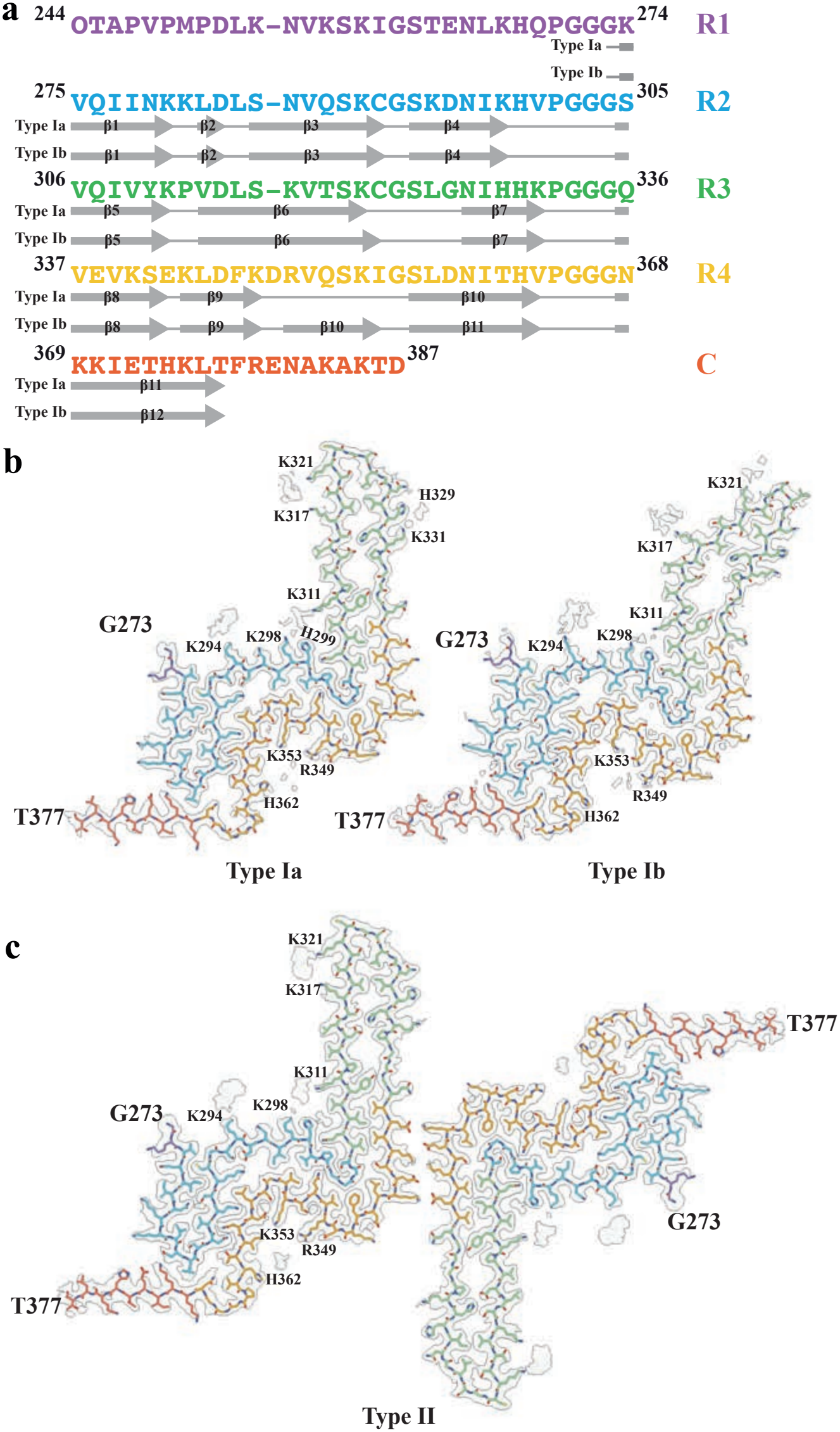
Cryo-EM structures of tau filaments from the amygdala of Case 1. (a), Amino acid sequence of tau residues 244-387. Residues forming the tau filament cores are indicated below the sequence, with β-strands shown as arrows and loops as thin lines. (b), Cryo-EM density maps (transparent grey) and atomic models of Type Ia (left) and Type Ib (right) filaments. (c), Cryo-EM density map (transparent grey) and atomic model of Type II filaments.

Type I variants (a) and (b) are mainly distinguished by the conformation of the long arm, which is straight in variant (a), but bends away from the filament axis at residues V313 and G335 in variant (b). The flipping of L325 and C332 further contributes to a sharper turn in the long arm of variant (b). The other difference is the inversion of the side chain orientations of residues Q351 and S352. In variant (b), these residues are part of β-strand 10, with Q351 pointing out and S352 being on the inside of the two-layered fold, whereas in variant (a) these residues adopt opposite orientations, breaking the β-strand and allowing Q351 to form additional hydrogen bonds with the backbone carbonyl oxygen of residue P301 from the opposing layer. The amyloid packing difference (APD) (37) between variants (a) and (b) is 15% (Figure S11).

In DiT Type II tau filaments, two identical protofilaments with variant (a) of the DiT fold are packed with C2 symmetry. At the interface between protofilaments, residues E338, K340, E342 and K343 from one protofilament form electrostatic interactions with residues K343, E342, K340 and E338 from the other protofilament (Figure 7).

Non-proteinaceous densities were observed in Type Ia, Type Ib and Type II filaments near K294, K298-H299-K311, K317-K321 and R349-K353-H362, with an additional weaker density near H329-K331 in Type Ia filaments. Local conformational differences caused K317 and K321 to point to the same additional density in Type Ia filaments, whereas they pointed to separate densities in Type Ib filaments. These densities are located near clusters of basic residues and may represent negatively charged cofactors that neutralise positive charges on the filament surface.

### Comparison with other tau filament folds

The conformation of the long arm of variants (a) and (b) is conserved in some tau folds (Figure 8). The long arm of variant (a) is similar to those of tau filaments with the Pick fold (6) and the three-lobed fold of FTDP-17T-P301L (42) between residues Q307-V339. The structural similarity between variant (a) of the DiT fold and the P301L tau fold extends to the R2-R3 junction, with the contiguous sequence K294-K347 (approximately one half of each fold) adopting practically the same backbone conformation. APDs are 47% [DiT fold variant (a) versus Pick fold] and 50% [DiT fold variant (a) versus FTDP-17T-P301L fold] (Figure S11).

**Figure 8.**
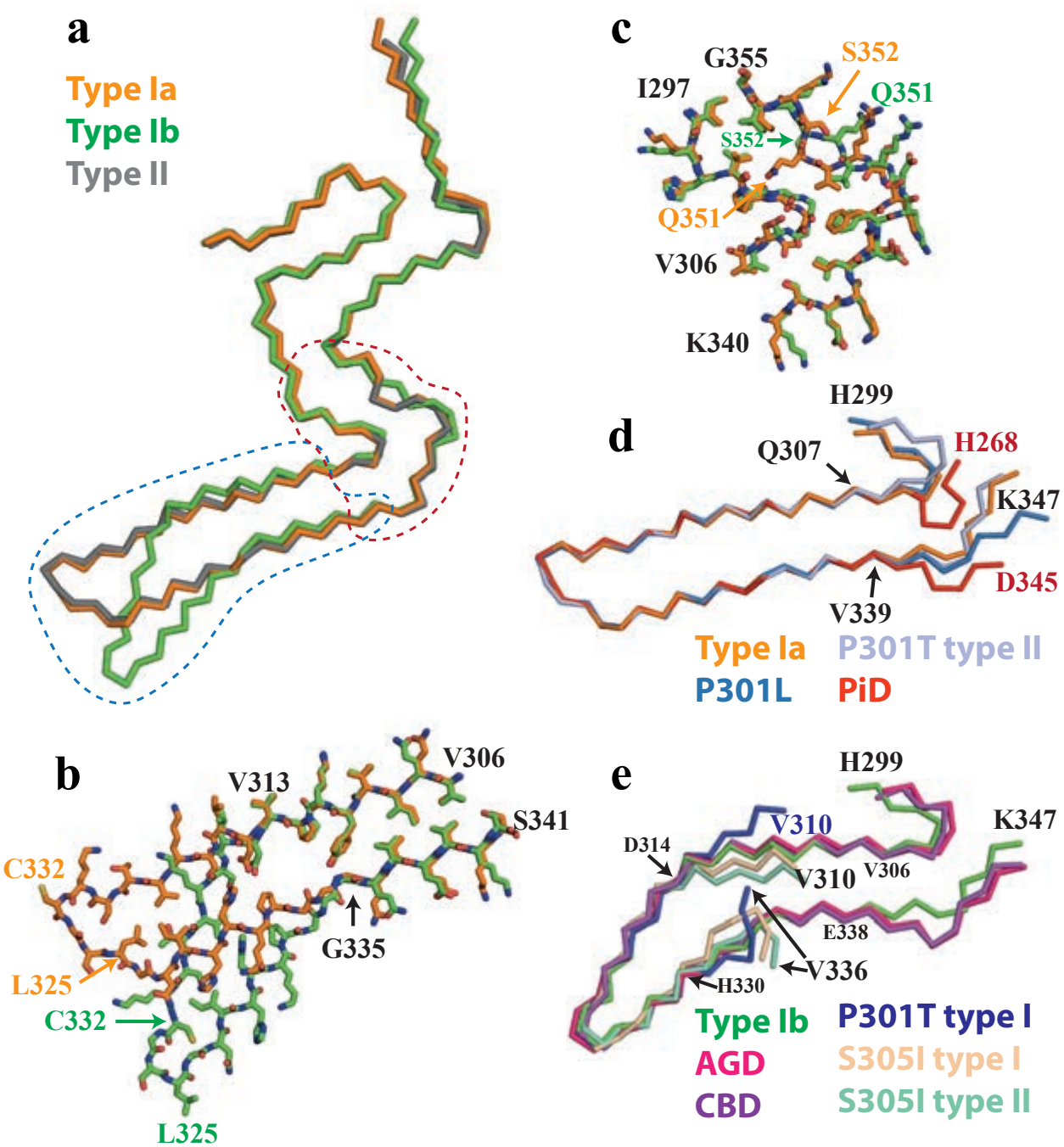
Comparison with other tau folds. (a), Superposition of the protofilament structures of Type Ia, Type Ib and Type II tau filaments of DiT. (b,c), Structural comparison of the regions indicated by dashed outlines in (a). (d), Superposition of DIT variant (a), FTDP-17T-P301L (PDB:9GG0), FTDP-17T-P301T Type II (PDB:9GG6) and Pick (PDB:6GX5) tau folds. (e), Superposition of DiT variant (b), AGD (PDB:7P6D), CBD (PDB:6TJO), FTDP-17T-P301T Type I (PDB:9GG1), FTDP-17T-S305I Type I (PDB:10IJ) and FTDP-17T-S305I Type II (PDB:10IK) tau folds.

The long arm of variant (b) resembles tau filaments from CBD (47) between residues V306-E338 and tau filaments from FTDP-17T P301T with the Type I fold (42) between residues D314-H330, with overall APDs of 50% and 56% (Figure S11). The similarity of DIT fold variant (b) to the CBD fold extends to the segment from R4 that wraps around slightly different structures at the R2-R3 junction, with the contiguous sequence V300-I354 (also approximately one half of each fold) adopting a similar backbone conformation. The DiT fold differs substantially from the three-layered PSP, GGT and GPT tau folds (40), with an APD of 83% between DIT variant (b) and the PSP tau fold, and an APD of 70% between DiT variant (a) and the Alzheimer tau fold (8) (Figure S11).

## DISCUSSION

Here we describe two cases of parkinsonism and frontotemporal dementia with abundant 4R tau filamentous inclusions in nerve cells and glial cells, chiefly astrocytes, and a novel two-layered tau filament fold. The cryo-EM structures of this DiT tau fold have provided an extension of the previously determined structure-based classification of sporadic and inherited tauopathies (6–8,11,13,24,26–30,39,40–42,47) (Figure 9).

**Figure 9.**
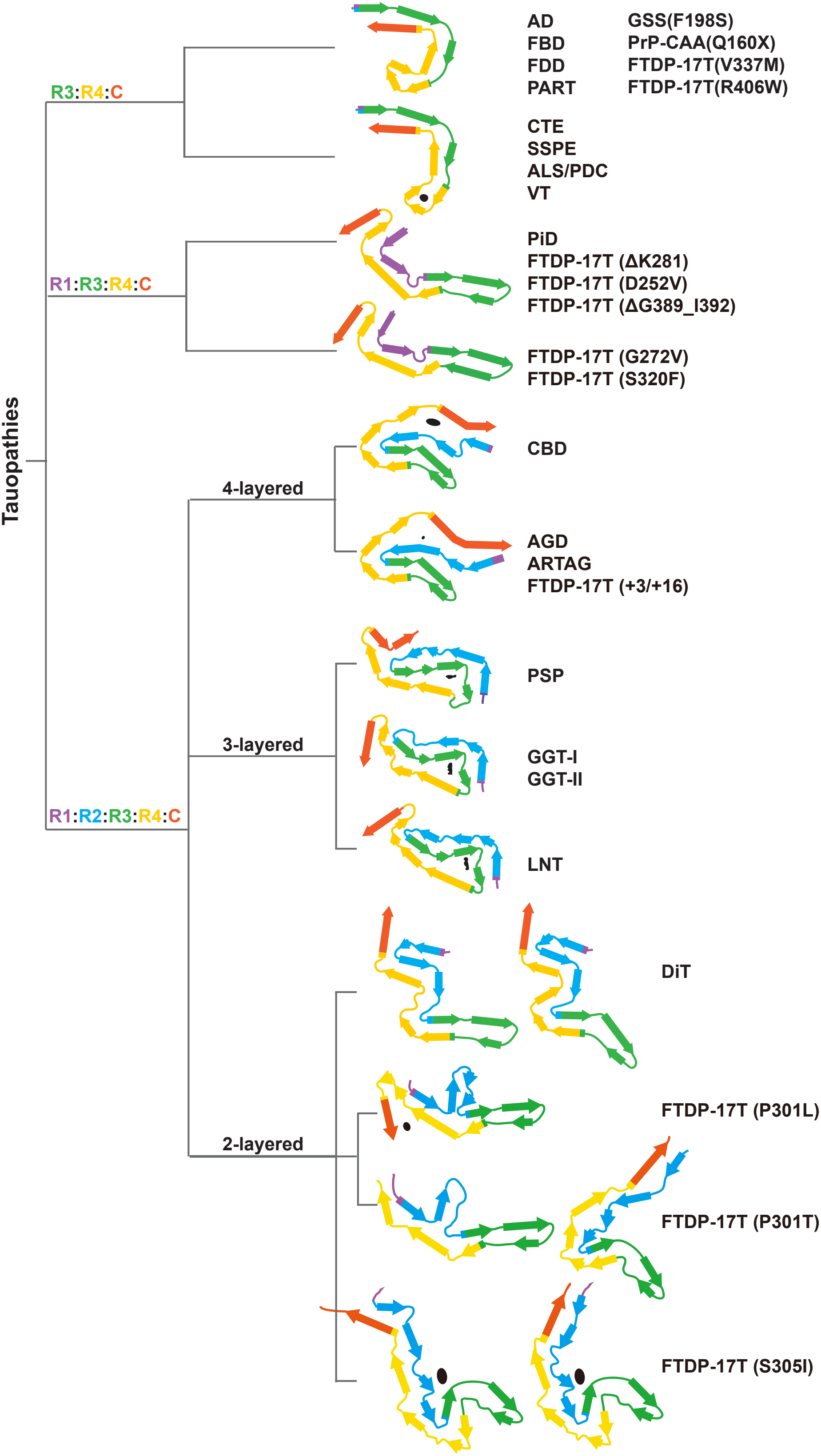
Structure-based classification of sporadic and inherited tauopathies. Dendrogram of tauopathies based on cryo-EM tau filament structures. The DiT fold is the only two-layered fold of sporadic 4R tauopathies. Cases of FTDP-17T are caused by mutations in *MAPT* and their 4R tau folds are also two-layered. Internal non-proteinaceous densities are shown in black.

A clinical diagnosis of PSP was considered and the neuropathological findings in both cases were consistent with some features of the parkinsonian form of PSP (PSP-P) (18,31). However, the tau pathology was more severe than in typical PSP, especially in the amygdala, the hippocampus, the globus pallidus, the subthalamic nucleus, the substantia nigra, the red nucleus and the superior colliculus. These cases are most reminiscent of the pallido-nigro-luysial degeneration variant of PSP (2). However, the two-layered tau fold is novel and differs markedly from the three-layered fold of PSP (40). Determination of the cryo-EM structures of amyloid filaments from human brains has shown that specific folds characterise different neurodegenerative diseases, an implication being that a new fold defines a new disease (36). Thus, we have previously reported that the three-layered GPT fold defines LNT (40). We name the new fold described here the DiT fold and the disease Diffuse 4R Tauopathy associated with parkinsonism and frontotemporal dementia. The relative seeding abilities of tau filaments from DiT remain to be determined. Different tau folds can have distinct seeding abilities. Thus, recent work using tau seeds from the brains of individuals with AD and CBD has shown that the structures of tau filaments determine the abundance and the cellular location of inclusions (21).

In DiT, tau-positive inclusions were widespread in nerve cells and glial cells. By double-labelling immunofluorescence, most astrocytes with 4R tau inclusions were GFAP-negative, suggesting that reactive astrogliosis occurred in response to the formation of neuronal and glial tau inclusions. However, some GFAP-positive astrocytes were tau-positive, suggestive of phagocytosis. Reactive astrogliosis has been shown to be sufficient for giving rise to some of the molecular and cellular changes associated with neurodegeneration (14).

By cryo-EM, the same Type Ia and Type II DiT tau filaments were present in the amygdala, the frontal cortex and the frontal white matter. It indicates that the DiT fold is conserved between nerve cells and glia from different brain regions. Previous work on other folds showed that tau filament structures were invariant between brain regions and cell types (13,27,28,30,39,40–42). In the amygdala, Type I filaments with variant (b) of the DiT fold were also present. It remains to be seen if this variant is specific for brain regions with a large proportion of nerve cell inclusions.

By sharing the common substructure encompassing R3 and part of R4 of tau, the two-layered DiT tau fold resembles more closely the four-layered folds of AGD and CBD than the three-layered folds of PSP, GGT and GPT (40). Moreover, this substructure is conserved across multiple tau folds in 4R tauopathies, including the AGD and CBD folds (40) and several folds associated with *MAPT* mutations, such as P301L, P301T (42) and S305I (24), as well as in 3R tauopathies with the Pick fold (6,30,42) and its variants (30). Whether these conserved substructures reflect common features of the pathological microenvironment warrants further investigation.

By immunoblotting of sarkosyl-insoluble fractions from DiT brains, we observed strong bands of 64 and 68 kDa using antibody BR134 that recognises all six human brain tau isoforms (10), indicative of the presence of 4R tau isoforms (43). These bands were also positive with antibodies RD4 and anti-4R, which are specific for 4R tau. In addition, we observed the presence of 37 kDa tau bands that have previously been described in cases with the four-layered CBD and AGD folds (40,47). They correspond to tau truncated at residues 168-169 (44). By contrast, in cases with the three-layered PSP and GGT folds, a strong tau band of 33 kDa is observed (40). Assembled full-length tau is probably cleaved in the fuzzy coat, with the size differences between the 33 kDa and 37 kDa bands resulting from different arrangements of the ends of the structured cores. The present findings suggest that the two-layered DiT fold also gives rise to cleavage at residues 168-169.

In the amygdala, filaments with the Alzheimer and the CTE tau folds were also observed. These findings are consistent with the presence of some RD3 tau-positive inclusions. However, the latter were unlikely to account for 26% of amygdala filaments being either PHFs or CTE Type I tau filaments. If 26% of tau filaments had comprised all six human brain tau isoforms, the pattern of tau bands from sarkosyl-insoluble fractions and their relative intensities should have been different from what we observed. It therefore appears likely that many PHFs and CTE tau filaments were only made of 4R tau. We showed previously that under experimental conditions Alzheimer and CTE tau folds can be formed by 3R-only and 4R-only tau isoforms (19,20). This is reminiscent of the profile shift that has been described in the human hippocampus, whereby tau inclusions are 4R tau-immunoreactive, before they become 3R+4R tau-positive (46).

Determination of the structures of tau filaments by cryo-EM has shown that specific tau folds characterise different neurodegenerative diseases and that new folds define new diseases. It follows that DiT associated with parkinsonism and frontotemporal dementia is a new neurodegenerative disease.

## Acknowledgements

We thank the participants’ families for donating brain tissues, T. Darling, I. Clayson and J. Grimmett for help with high-performance computing and the EM facility of the Medical Research Council (MRC) Laboratory of Molecular Biology for help with cryo-EM data acquisition. We thank N. Maynard for technical help and M. Farlow for the clinical assessment of Case 1.

## Author contributions

BG, BSG, MHJ, KC and KLN selected cases and contributed to the neuropathologic studies. HJG and RV carried out molecular genetics. YS, CQ and JM performed immunoblotting. YS and CQ collected cryo-EM data. YS, CQ, AGM and SHWS analysed cryo-EM data. SHWS, MG and BG supervised the project. All authors contributed to the writing of the manuscript.

## Data availability

Cryo-EM maps were deposited to the EM Data Bank under the following accession numbers: EMD-xxxxx for Type Ia DiT filaments; EMD-xxxxx for Type Ib DiT filaments; EMD-xxxxx for Type II DiT filaments.

Corresponding refined atomic models were deposited to the PDB under the following accession codes: xxxx for Type Ia, xxxx for Type Ib and xxxx for Type II. Please address requests for materials to the corresponding authors.

## Copyright statement

For the purpose of open access, the MRC Laboratory of Molecular Biology has applied a CC BY public copyright licence to any Author Accepted Manuscript version arising

## SUPPLEMENTARY FIGURE LEGENDS

**Figure S1.**
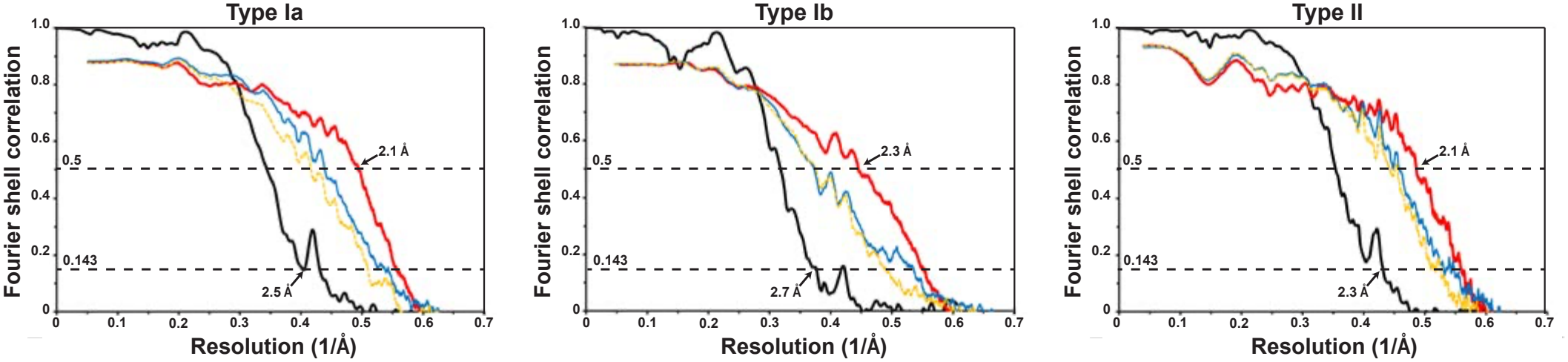
Cryo-EM resolution estimates. Fourier shell correlation (FSC) curves for cryo-EM maps and atomic models of DiT filaments Type Ia, Type Ib and Type II. FSC curves are shown between the two independently refined cryo-EM half-maps (black); between the final refined atomic model and the final cryo-EM map (red); between the atomic model refined against the first half-map and that half-map (blue); and between the atomic model refined against the first half-map and the second half-map (yellow).

**Figure S2.**
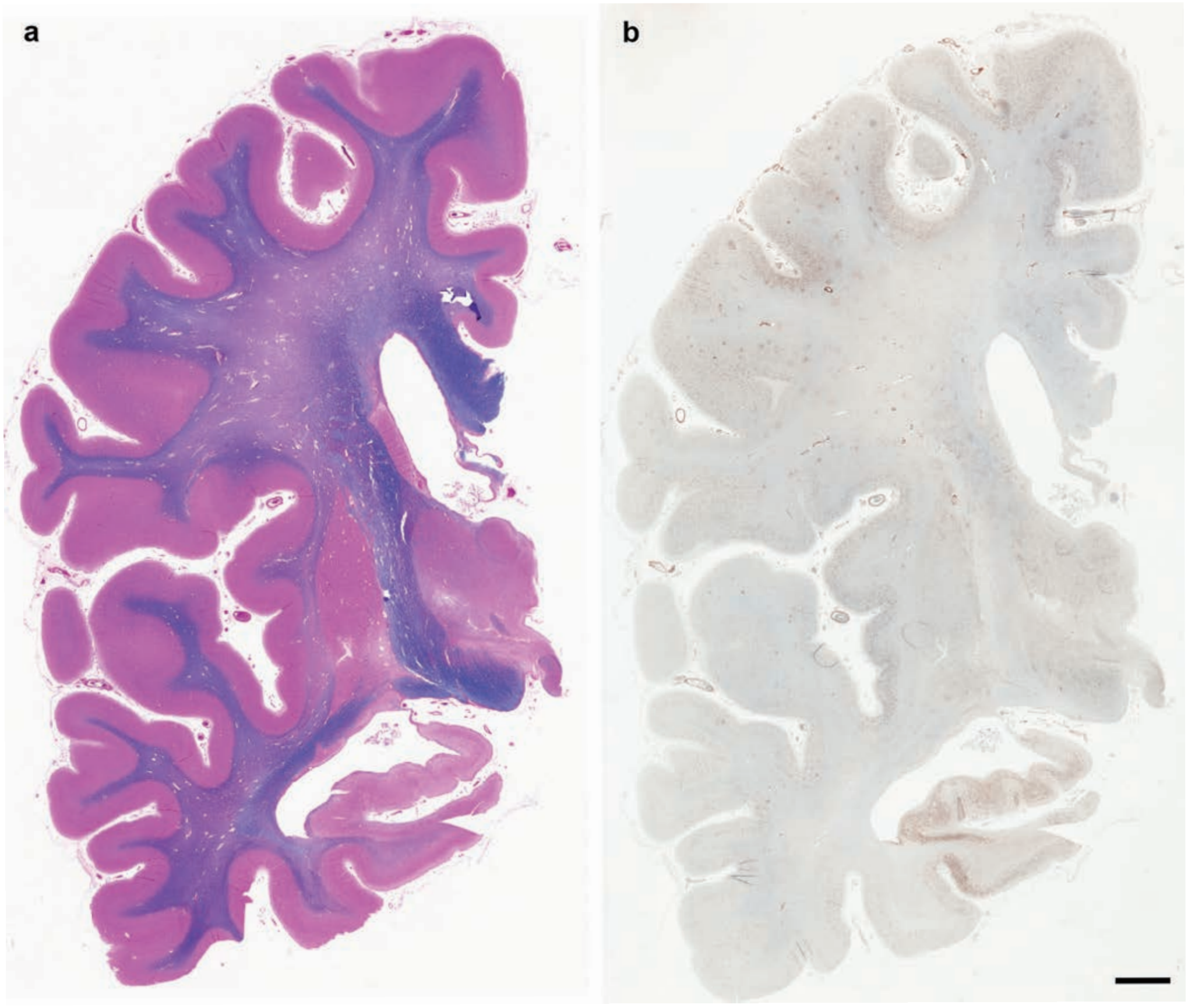
Low-power views of the left cerebral hemisphere from Case 1. (a), Coronal section stained with Luxol Fast Blue-Haematoxilin&Eosin showed frontal and temporal atrophy, as well as pallor of the myelin stain in the subcortical white matter. (b), Coronal section immunolabelled with antibody AT8 showed tau positivity throughout the cerebral cortex, the hippocampus, the putamen and the thalamus. Note stronger tau positivity in the hippocampus, the entorhinal cortex, the frontal cortex and the insular cortex than in the temporal cortex. Scale bars, 5 mm (a,b).

**Figure S3.**
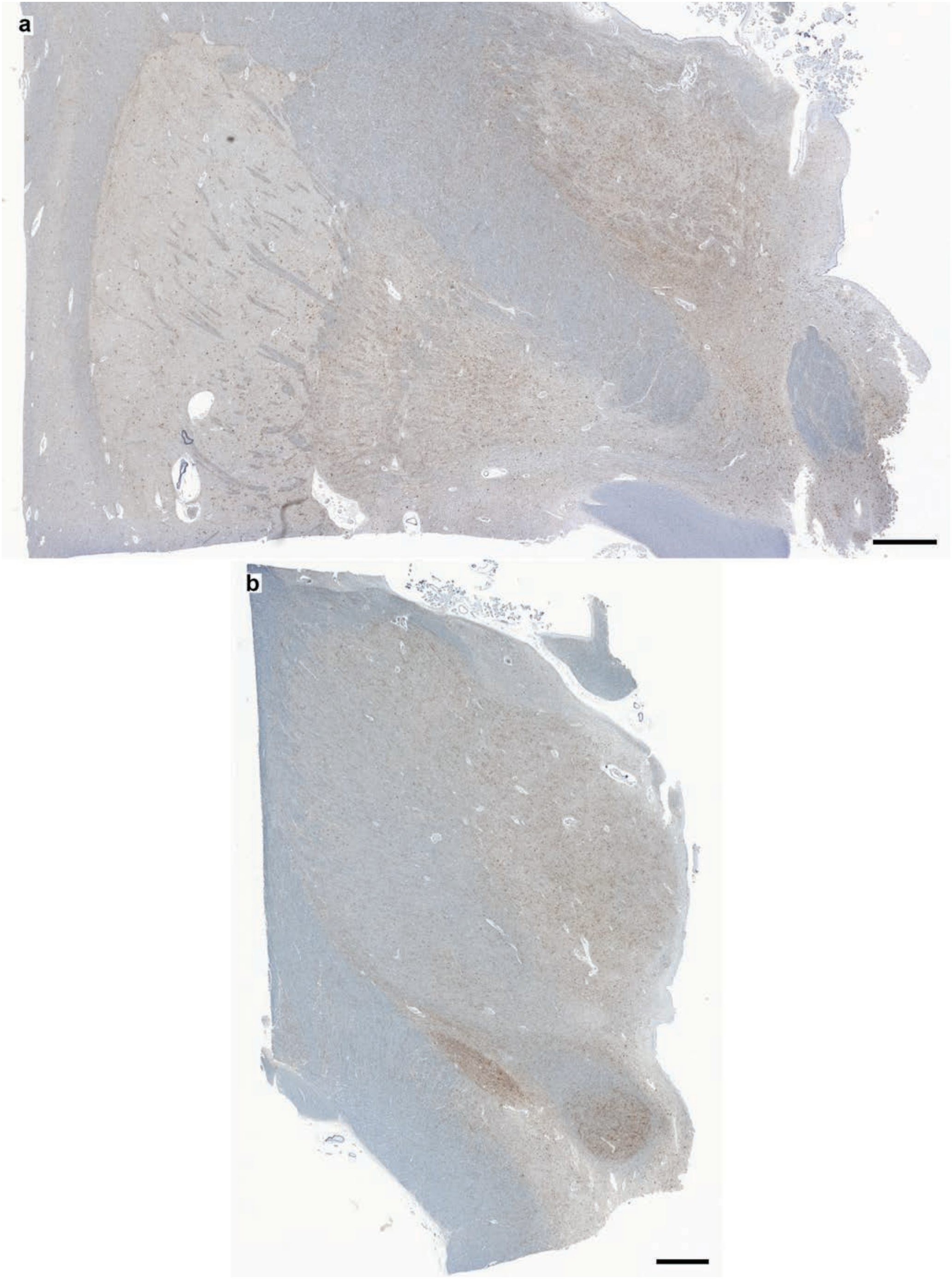
Low-power views of the left subcortical nuclei from Case 2. (a), Coronal sections immunolabelled with antibody AT8 showed tau positivity throughout the thalamus, the putamen and the globus pallidus. (b), Coronal sections immunolabelled with antibody AT8 showed tau positivity throughout the thalamus, the subthalamic nucleus and the red nucleus. Note the strong tau positivity in the subthalamic nucleus and the red nucleus. Scale bars, 2 mm (a,b).

**Figure S4.**
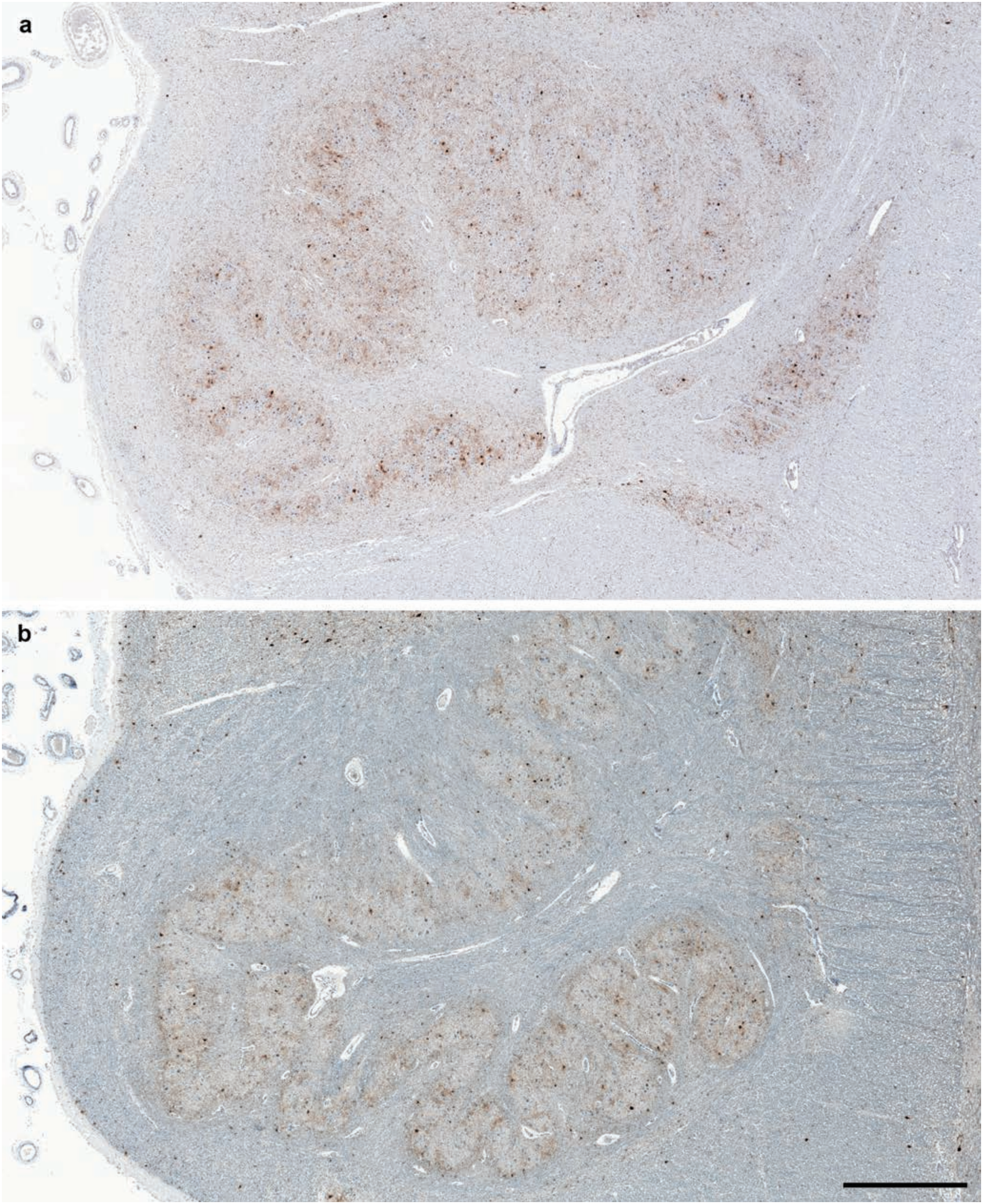
Low-power views of the left inferior olivary nucleus from Cases 1 and 2. Coronal sections immunolabelled with antibody AT8 showed tau positivity throughout the inferior olivary nucleus of Case 1 (a) and Case 2 (b). Scale bars, 1 mm (a,b).

**Figure S5.**
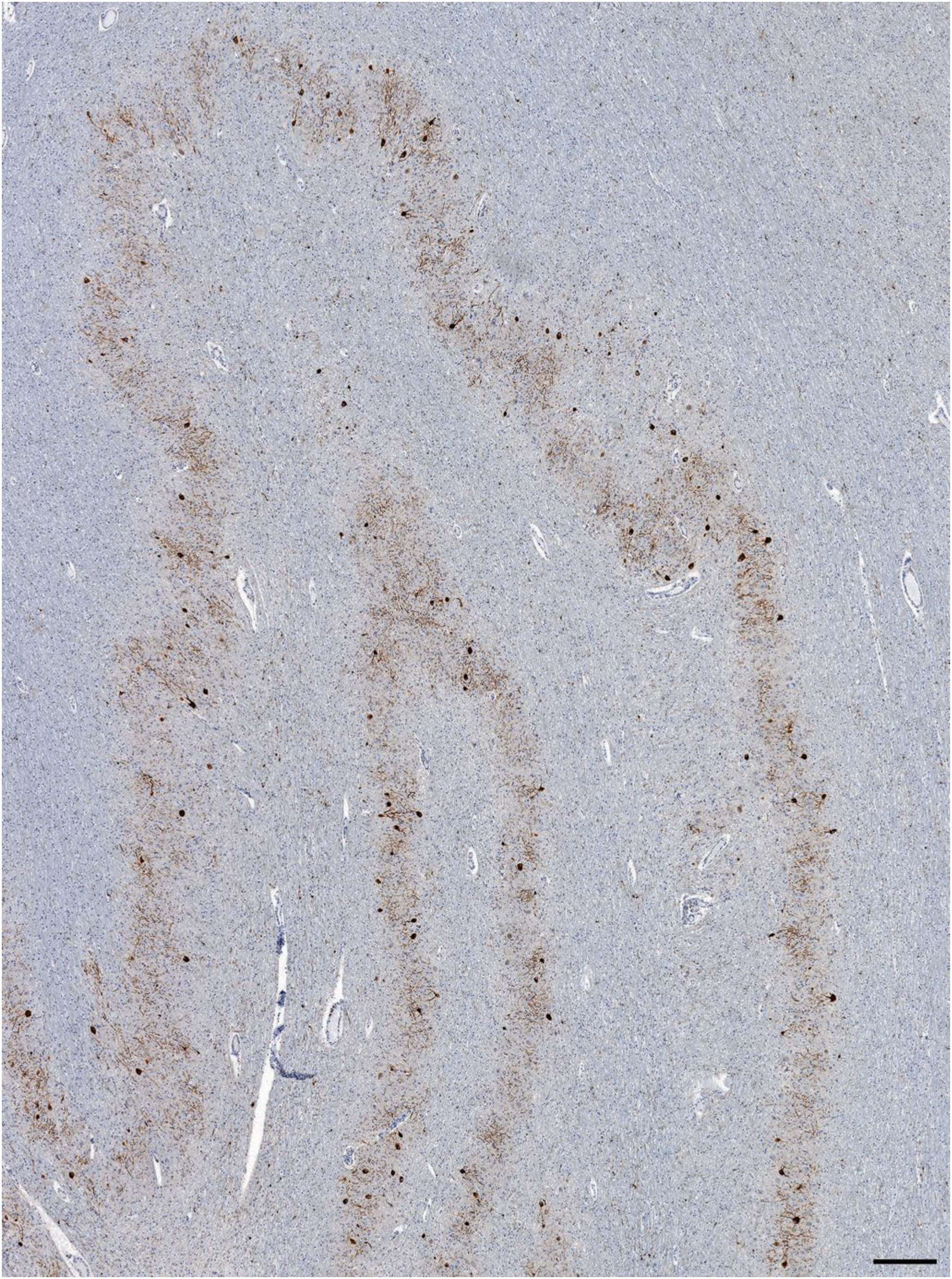
Low-power view of the cerebellar dentate nucleus from Case 2. Sagittal section immunolabelled with antibody AT8 showed tau positivity throughout the dentate nucleus. Scale bar, 300 μm.

**Figure S6.**
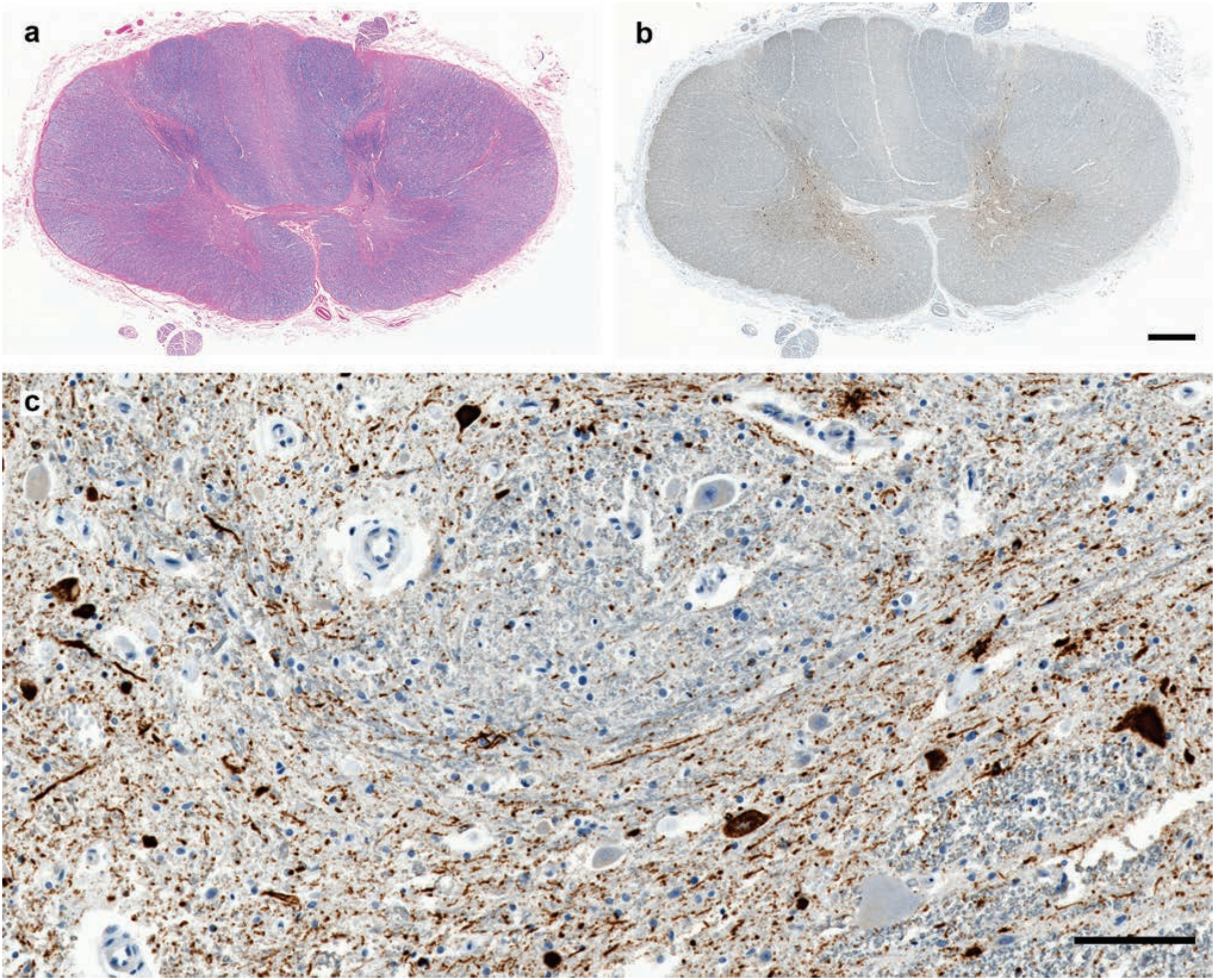
The cervical spinal cord from Case 2. (a), Low-power view of a coronal section stained with Luxol Fast Blue-Haematoxilin&Eosin showed diffuse pallor of the myelin stain in the white matter, especially at the level of the fasciculus gracilis. (b), Low-power view of a coronal section immunolabelled with antibody AT8 showed tau positivity in the posterior grey, the intermediate zone and the anterior grey. Scale bars, 5 mm. (c), High-power view of a coronal section of the posterior grey immunolabelled with antibody AT8 showed tau-positive nerve cells and glia. Scale bars, 1 mm (a,b).

**Figure S7.**
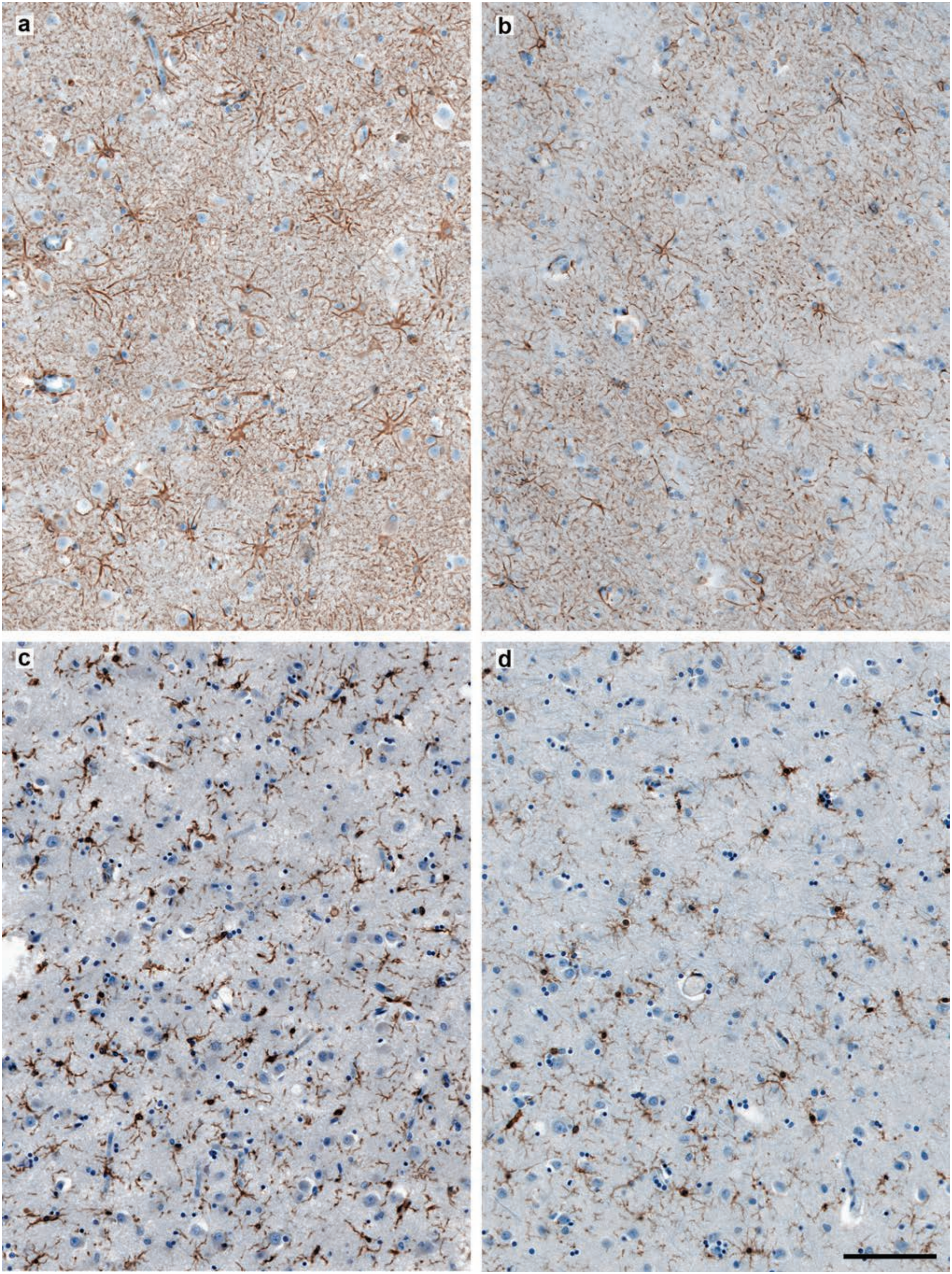
Astrocytic and microglial pathologies in the amygdala. Sections of the amygdala from Case 1 (a) and Case 2 (b) were labelled by anti-GFAP antibody and counterstained with haematoxylin. This antibody labelled astrocytes and their processes. Sections from Case 1 (c) and Case 2 (d) were also labelled by antibody IBA1 and counterstained with haematoxylin. This antibody labelled microglial cells and their processes. Scale bar, 100 μm (a-d).

**Figure S8.**
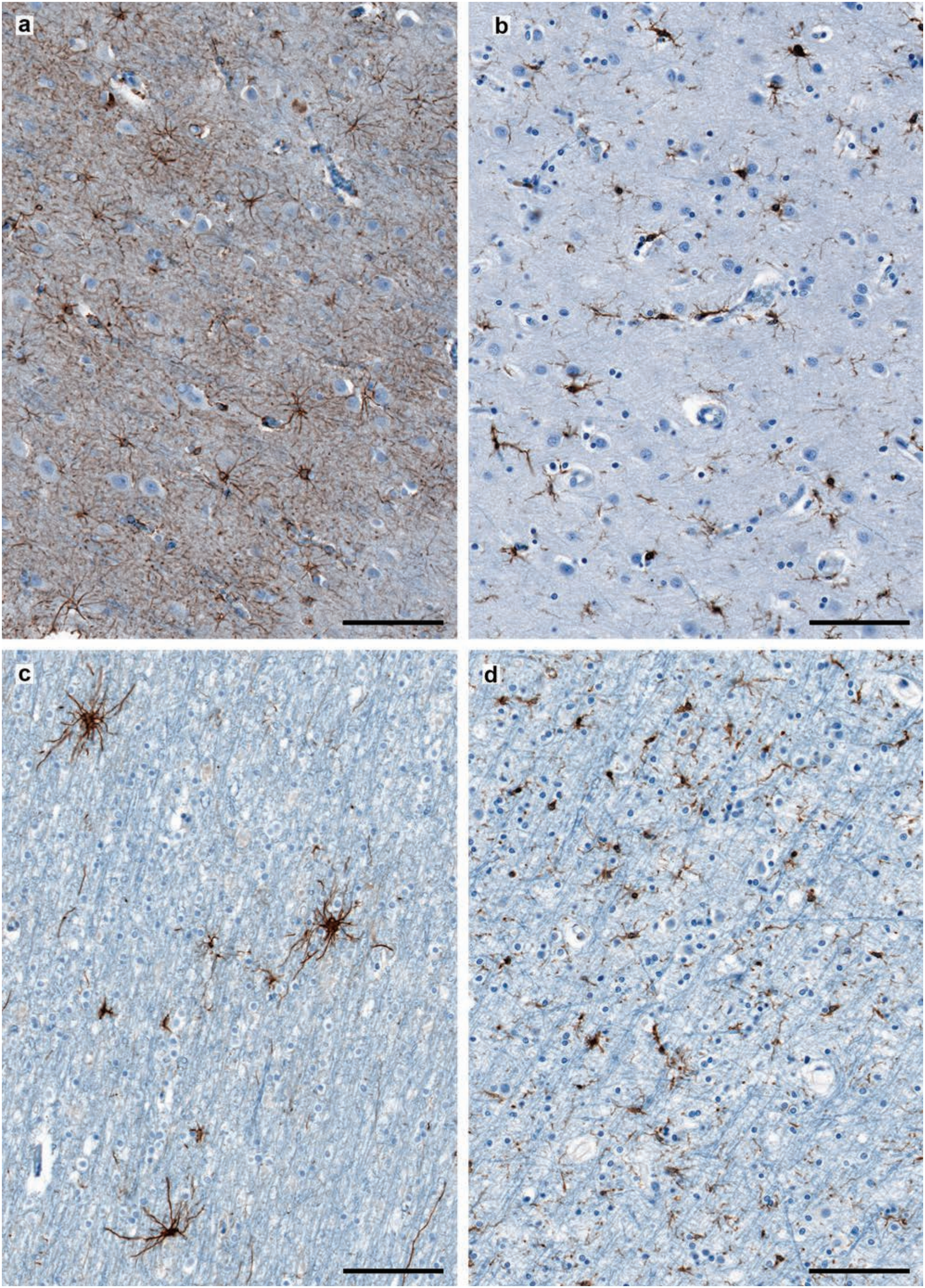
Astrocytic and microglial pathologies in the frontal cortex and frontal white matter. Sections of the frontal cortex (a) and the frontal white matter (c) from Case 2 were labelled by an anti-GFAP antibody and counterstained with haematoxylin. This antibody labelled astrocytes and their processes. Sections of the frontal cortex (b) and the frontal white matter (d) from Case 2 were labelled by antibody IBA1 and counterstained with haematoxylin. This antibody labelled microglial cells and their processes. Scale bars, 100 μm (a-d).

**Figure S9.**
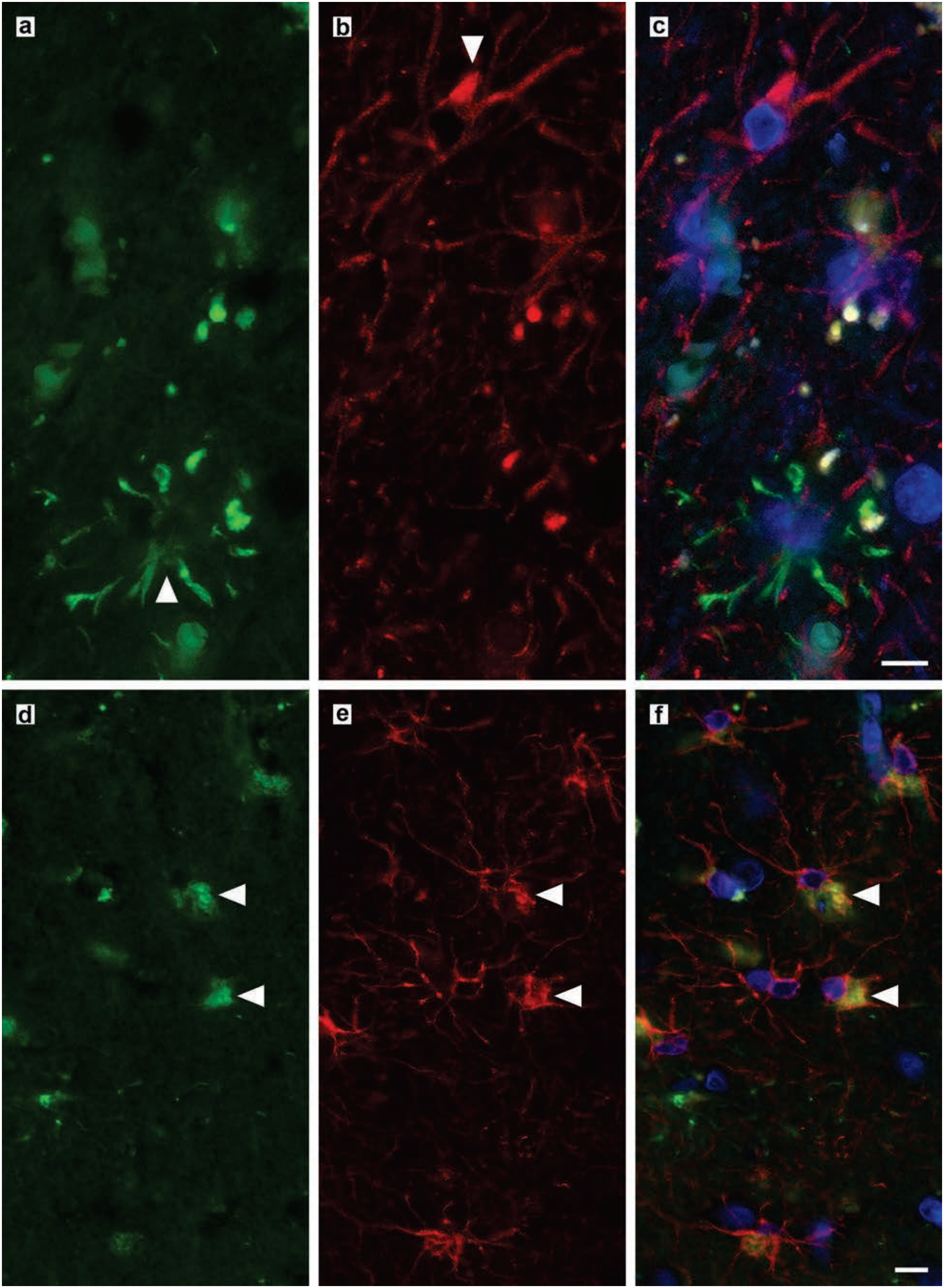
Double-labelling immunofluorescence for tau and GFAP in the frontal cortex. Sections of the frontal cortex from Case 1 were labelled using AT8 and anti-GFAP antibodies. Astrocytes labelled for tau are shown in green (a, arrowhead) and astrocytes labelled for GFAP are shown in red (b, arrowhead), with nuclei shown in blue (c,f). Merged images show each type of astrocyte (c). Some tau positivity (green, arrowhead) is also shown in panel (d). A GFAP-positive astrocyte (red) is seen in (e) and its cytoplasm contains a cavity (arrowheads). In the merged image, tau positivity is contained within the cavity (f, arrowheads), suggestive of phagocytosis by the astrocyte. Scale bars, 7.5 μm (a-c), 10 μm (d-f).

**Figure S10.**
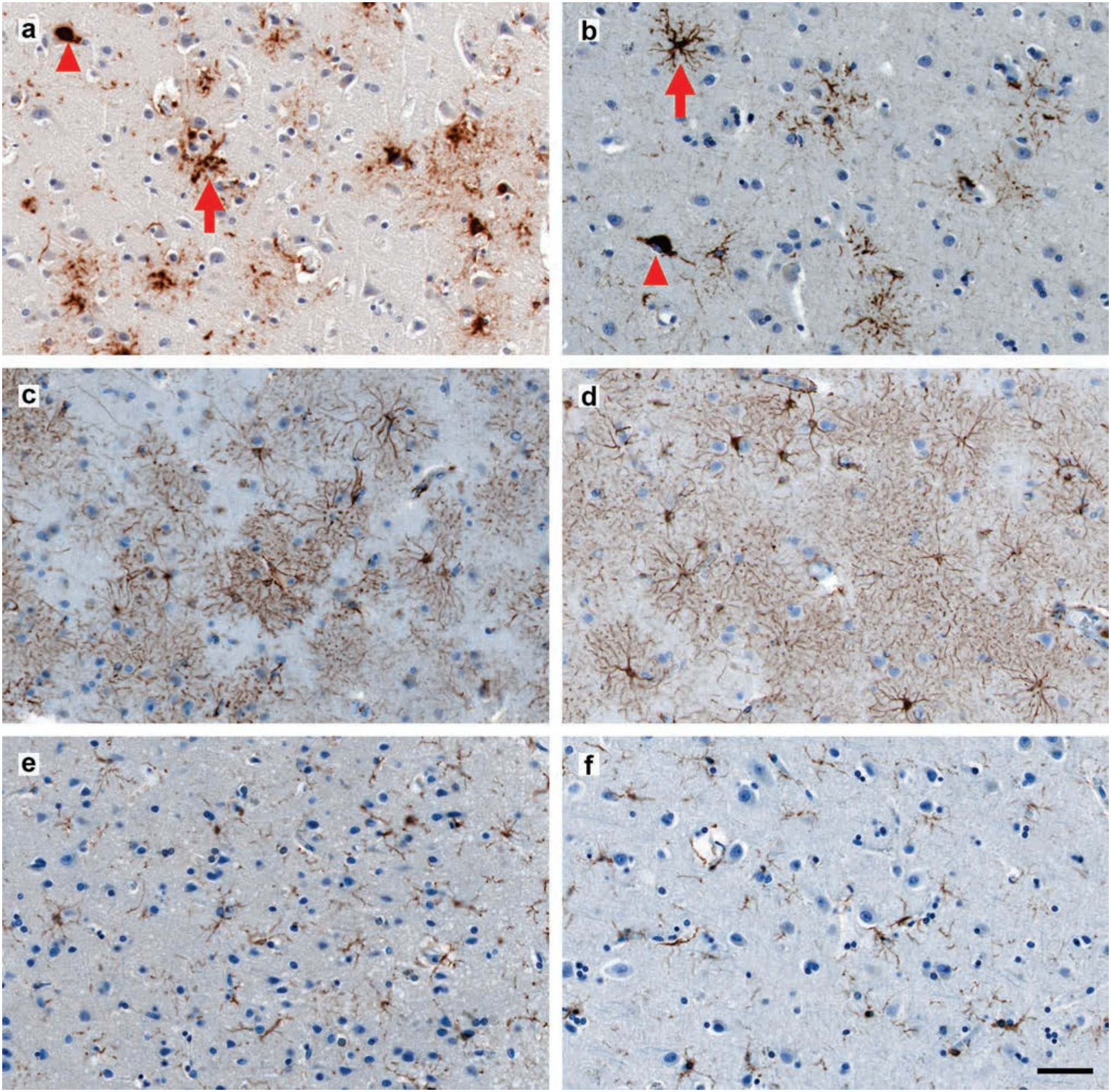
Tau pathology and reactive gliosis in the temporal cortex. Sections of the temporal cortex from Case 1 (a,c,e) and Case 2 (b,d,f) were labelled by antibody AT8 (a,b), anti-GFAP antibody (c,d), antibody IBA1 (e,f) and counterstained with haematoxylin. Like in the frontal cortex, there were numerous tau-positive astrocytes (arrow) and the glial reaction was extensive, with many GFAP-positive astrocytes. Scale bars, 300 μm (a-d).

**Figure S11.**
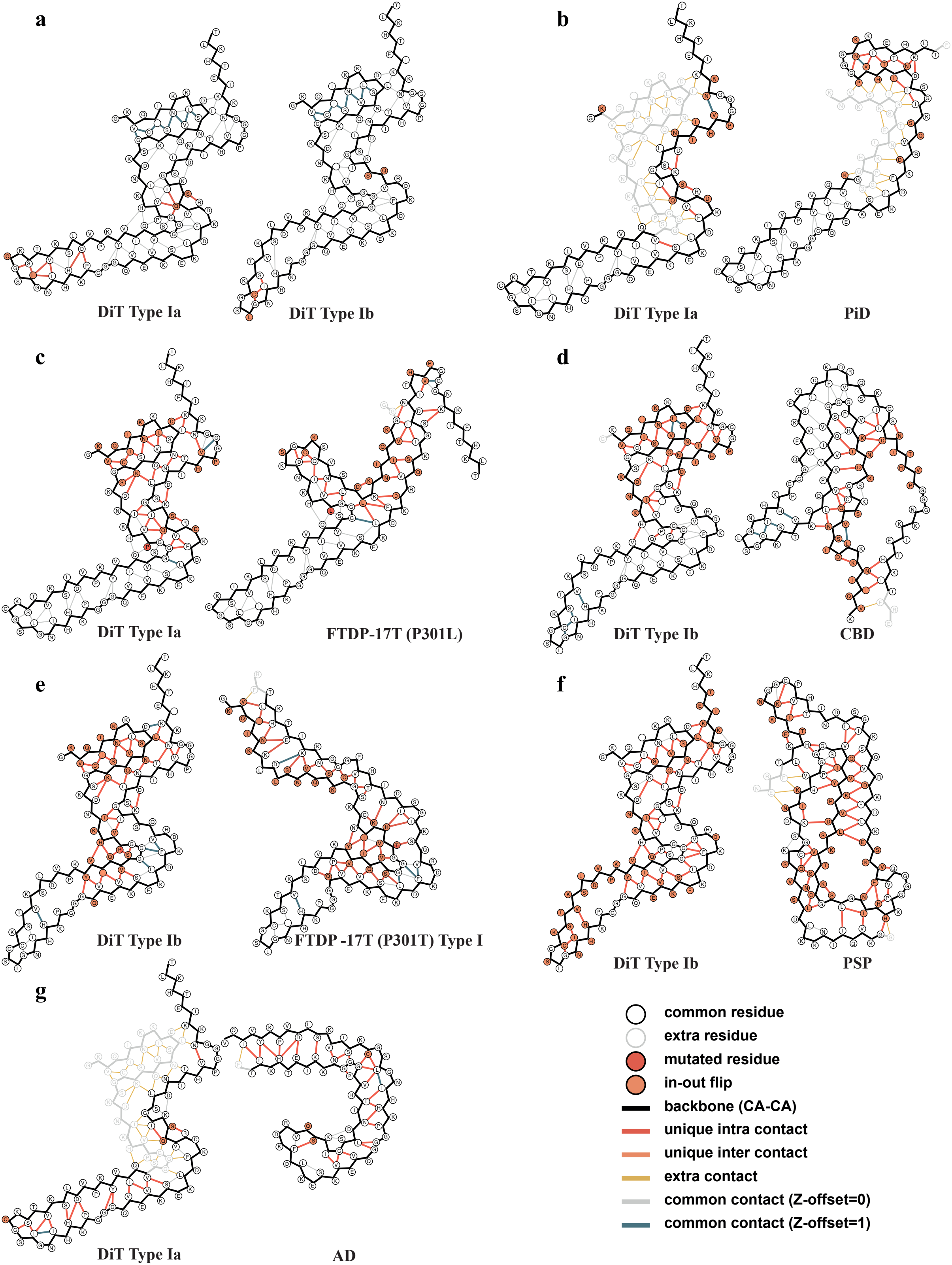
Amyloid packing differences. a, DiT fold variant (a) versus variant (b). b, DiT fold variant (a) versus Pick tau fold. c, DiT fold variant (a) versus FTDP-17T-P301L tau fold. d, DiT fold variant (b) versus CBD tau fold. e, DiT fold variant (b) versus FTDP-17T-P301T Type I tau fold. f, DiT fold variant (b) versus PSP tau fold. g, DiT fold variant (b) versus AD tau fold. The DiT variant that was most similar to a given tau fold was used in (b-g). Side chain packing interactions (i.e. residue pairs with any side chain atoms, including Cα atoms for glycines, below 4.5 Å from each other) are shown in grey lines if they exist in both folds and in dark orange lines if they exist in only one of the folds. Mutated residues are highlighted by red circles; residues that have a different side chain orientation, i.e. facing either the inside or the outside of the ordered core, are highlighted by orange circles. The amyloid packing difference (APD) is a metric for the quantitative comparison of amyloid folds (37), which is calculated as the percentage of residues that are unique in the largest fold and are engaged in unique contacts in one of the folds, or that have a different inside-out orientation between the two folds. It is 15% for DiT fold variants (a versus b); 59% for DiT fold variant (a) versus Pick fold; 47% for DiT fold variant (a) versus FTDP-17T-P301L fold; 50% for DiT fold variant (b) versus CBD fold; 56% for DiT fold variant (b) versus FTDP-17T-P301T Type I fold; 83% for DiT fold variant (b) versus PSP fold; 70% for DiT fold variant (a) versus AD fold.

**Table S1.** Cryo-EM data collection, refinement and validation statistics.

|  | Case 1 AMY |  |  |  |  | Case 1 FCX |  | Case 1 FWM |  | Case 2 FCX |  |
|---|---|---|---|---|---|---|---|---|---|---|---|
| **Data collection and processing** |  |  |  |  |  |  |  |  |  |  |  |
| EM type | Titan Krios |  |  |  |  | Titan Krios |  | Titan Krios |  | Titan Krios |  |
| Detector | Falcon 4 |  |  |  |  | K3 |  | Falcon 4 |  | K3 |  |
| Voltage (kV) | 300 |  |  |  |  | 300 |  | 300 |  | 300 |  |
| Electron exposure (e–/Å2) | 42 |  |  |  |  | 42 |  | 40 |  | 40 |  |
| Defocus range (μm) | -1.1 to -2.4 |  |  |  |  | -1.2 to -2.6 |  | -1.3 to -2.5 |  | -1.0 to -2.0 |  |
| Pixel size (Å) | 0.824 |  |  |  |  | 0.93 |  | 0.824 |  | 0.826 |  |
| Initial particle images (no.) | 784,952 |  |  |  |  | 266,546 |  | 190,073 |  | 832,315 |  |
|  | Type Ia | Type Ib | Type II | PHF | CTE | Type Ia | Type II | Type Ia | Type II | Type Ia | Type II |
| Symmetry imposed | C1 | C1 | C2 | C1 | C1 | C1 | C2 | C1 | C2 | C1 | C2 |
| Final particle images (no.) | 20,069 | 11,023 | 22,775 | 135,392 | 10,980 | 11,222 | 12,695 | 143,254 | 4,685 | 134,310 | 101,204 |
| Map resolution (Å)<br>FSC threshold (0.143) | 2.50 | 2.66 | 2.32 | 2.92 | 3.14 | 3.60 | 3.28 | 2.89 | 3.51 | 3.3 | 3.1 |
| Helical twist (o) | -0.85 | -0.63 | -0.70 | 179.42 | 179.41 | -0.79 | -0.66 | -0.70 | -0.65 | -0.73 | -0.65 |
| Helical rise (Å) | 4.78 | 4.79 | 4.78 | 2.39 | 2.39 | 4.88 | 4.88 | 4.79 | 4.79 | 4.79 | 4.79 |
| **Refinement** |  |  |  |  |  |  |  |  |  |  |  |
| Initial model used (PDB code) |  |  |  |  |  |  |  |  |  |  |  |
| Model resolution (Å)<br>FSC threshold (0.5) |  |  |  |  |  |  |  |  |  |  |  |
| Map sharpening B factor (Å2) | -19.53 | -18.14 | 27.15 |  |  |  |  |  |  |  |  |
| Model composition |  |  |  |  |  |  |  |  |  |  |  |
| Non-hydrogen atoms | 2358 | 2358 | 4716 |  |  |  |  |  |  |  |  |
| Protein residues | 315 | 315 | 630 |  |  |  |  |  |  |  |  |
| B factors (Å2)<br>Protein | 13.83 | 61.37 | 39.73 |  |  |  |  |  |  |  |  |
| R.m.s. deviations |  |  |  |  |  |  |  |  |  |  |  |
| Bond lengths (Å) | 0.006 | 0.005 | 0.004 |  |  |  |  |  |  |  |  |
| Bond angles (°) | 0.784 | 0.647 | 0.796 |  |  |  |  |  |  |  |  |
| Validation |  |  |  |  |  |  |  |  |  |  |  |
| MolProbity score | 1.43 | 1.06 | 1.44 |  |  |  |  |  |  |  |  |
| Clashscore | 3.72 | 2.69 | 3.10 |  |  |  |  |  |  |  |  |
| Poor rotamers (%) | 0.00 | 0.00 | 0.00 |  |  |  |  |  |  |  |  |
| Ramachandran plot |  |  |  |  |  |  |  |  |  |  |  |
| Favored (%) | 96.12 | 98.06 | 95.15 |  |  |  |  |  |  |  |  |
| Allowed (%) | 3.88 | 1.94 | 4.85 |  |  |  |  |  |  |  |  |
| Disallowed (%) | 0.00 | 0.00 | 0.00 |  |  |  |  |  |  |  |  |
| EMDB |  |  |  |  |  |  |  |  |  |  |  |
| PDB |  |  |  |  |  |  |  |  |  |  |  |

**Table S2.**

| **Anatomic Area** | **Case 1** |  | **Case 2** |  |
|  | **GFAP Burden** | **IBA1 Burden** | **GFAP Burden** | **IBA1 Burden** |
|---|---|---|---|---|
| Superior Frontal Cortex | ++++ | +++ | ++ | ++ |
| Cingulate Gyrus | ++++ | ++++ | ++ | ++ |
| Middle Frontal Cortex | +++ | +++ | +++ | ++ |
| Inferior Frontal Cortex | ++ | ++ | ++ | ++ |
| Superior Temporal Cortex | ++/+++ | +++ | ++ | +++ |
| Middle Temporal Cortex | +++ | ++/+++ | +++ | +++ |
| Inferior Temporal Cortex | ++/++++ | +++ | +++ | +++ |
| Pre Central Gyrus | +/+++ | ++ | ++/+++ | +++ |
| Post Central Gyrus | +/+++ | +++ | ++ | +++ |
| Calcarine Cortex | + | ++ | ++ | + |
| Caudate Nucleus | +++ | +++ | +/++ | ++ |
| Putamen | +/++++ | ++/++++ | ++ | ++ |
| Nucleus Accumbens | ++++ | +++/++++ | ++ | +++ |
| Globus Pallidus | +++ | ++++ | +++ | ++ |
| Substantia Innominata | ++/+++ | +++ | +/++ | +++ |
| Claustrum | +++ | ++ | ++ | + |
| Insular Cortex | +++ | ++ | ++ | ++/+++ |
| Amygdala | +++/++++ | ++++ | +++ | +++ |
| Thalamus | ++/++++ | +++/++++ | ++/+++ | +++ |
| Subthalamic Nucleus | +++ | +++ | + | +++ |
| Hippocampus, anteriorly | +++/++++ | ++++ | ++ | +++ |
| Hippocampus | +/++++ | +++ | +++ | +++ |
| Fascia Dentata | +++ | ++++ | + | + |
| Entorhinal Cortex | ++++ | ++++ | +++ | ++ |
| Cerebellar Cortex | +++ | ++ | + | + |
| Dentate Nucleus | ++ | +++ | + | +++ |
| Periaqueductal grey | +++/++++ | +++ | +++ | ++ |
| Superior Colliculus | +++/++++ | ++++ | +++ | +++ |
| Substantia Nigra | ++++ | ++++ | ++ | ++ |
| Red Nucleus | ++ | +++ | +++ | +++ |
| Locus Coeruleus | ++++ | ++++ | ++ | ++ |
| Raphe Nucleus | ++ | +++ | + | + |
| Pontine Nuclei | ++ | ++++ | +/++ | +/++ |
| Inferior Olivary Nucleus | +++ | ++++ | + | +++ |
| Arcuate Nucleus | + | +++ | + | +++ |
| Spinal Cord Cervical, Thoracic, Lumbar-Sacral | N/A | N/A | + | ++ |

## SUPPLEMENTARY INFORMATION

### Neuropathology: Anatomical Areas Studied

The following CNS areas were studied using sections obtained from 35 individual tissue blocks: superior frontal gyrus, middle frontal gyrus, inferior frontal gyrus, anterior cingulate gyrus, insular cortex, superior temporal gyrus, middle temporal gyrus, inferior temporal gyrus, subcortical white matter of the frontal, temporal, parietal, and occipital lobes, hippocampus at two levels, entorhinal cortex, precentral gyrus, postcentral gyrus, inferior parietal lobule, posterior cingulate gyrus, precuneus, occipital gyri including the striate area, head and body of the caudate nucleus, putamen, globus pallidus, amygdala complex, claustrum, thalamus, subthalamic nucleus, corpus callosum, internal capsule, cerebellar cortex, dentate nucleus, midbrain, pons, medulla, choroid plexuses, and ependymal lining of the lateral ventricles. For Case 2, we also studied sections obtained from the spinal cord at cervical, thoracic, lumbar, and sacral levels,

